# Free choice modulates the neural dynamics of reward-based learning in humans

**DOI:** 10.64898/2026.12.17.775046

**Authors:** Ryuta Aoki, Kazuki Iijima, Hiroshige Takeichi, Kenji Matsumoto, Mitsunari Abe, Takashi Hanakawa, Madoka Matsumoto

**Author notes:** Correspondence author (Madoka Matsumoto).

## Abstract

A sense of control over one’s actions contributes to well-being, yet the neural dynamics underlying the interaction between choice and reward processing remain unclear. Previous computational and behavioural studies have suggested that free choice enhances positive reward prediction errors (RPEs), generating a “free-choice premium” for freely selected options. Here, using magnetoencephalography in humans, we identified distinct whole-brain states characterized by increased frontal activity and state-specific patterns of inter-regional functional interactions that were differentially expressed during free and forced choice. Free choice was associated with a greater probability of transitioning from a state with increased task-evoked occupancy to a state showing a transient increase in occupancy during outcome feedback. At the regional level, dorsal striatal activity was more strongly associated with positive RPEs during free choice than forced choice, whereas activity in the pre-supplementary motor area was more strongly associated with chosen action value. Reinforcement learning model-derived variables were further related to participants’ subjective sense of control over outcomes. These findings reveal dynamic neural mechanisms linking action selection, reward prediction errors and value updating, providing a neurobiological framework for understanding how choice opportunities shape the sense of agency and the free-choice premium.

## Introduction

Self-determination, or making decisions for actions based on one’s own will, significantly influences well-being (*1–3*). Sociological studies have demonstrated that people’s sense of control in everyday life, such as the belief that one has free choice and control over their life, is a key component of happiness and life satisfaction (*4–6*). Research in educational and organizational psychology has also highlighted that providing choice opportunities in classrooms and workplaces enhances perceived control among students and employees, which impacts motivation and engagement as well as objective outcomes, including academic achievement and job performance (*7–10*). Decades of empirical work, including both laboratory experiments and field studies, have shown that allowing individuals to choose (as opposed to being forced to choose) yields affective and motivational benefits. These include increased positive emotions and reduced negative emotions, improved physical and mental health, and enhanced cognitive performance in learning and memory tasks (*11–16*).

An emerging line of research is to integrate the concepts related to the sense of control into the framework of reinforcement learning (RL) theories (*17, 18*). The RL framework offers a mechanistic account of how agents learn the value of options (e.g., stimuli and actions) through environmental feedback (*19*). Studies grounded in RL-based studies have advanced our understanding of the neural substrates of decision-making (*20–26*), mainly how the brain represents subjective value and updates it based on the difference between expected and actual outcomes (i.e., reward prediction error). A central question is: why might the same pair of actions and outcomes yield different value updates depending on whether the agent had a choice? Such questions can be computationally addressed within an extended RL framework that incorporates perceived control, which is typically maintained in free-choice contexts but diminished in forced-choice contexts. Indeed, prior studies integrating RL models with behavioral experiments suggest that free choice amplifies positive reward prediction error (i.e., reward prediction error in response to positive feedback), thereby assigning a “free-choice premium” (*27*) to voluntarily selected options, free *vs.* forced choice, even when the objective reward probabilities are identical (*28*). Recent studies employing similar task paradigms have also found that free vs. forced-choice contexts modulate how individuals learn from feedback information, including both positive and negative reward prediction errors, and may help explain cognitive biases such as confirmation bias (*29, 30*). These behavioral studies underscore the critical role of neural processes occurring between action execution and outcome feedback because the brain must not only retain information about the selected option but also whether the choice was self-determined. This information is then leveraged upon receiving outcomes to adaptively modulate feedback processing according to the choice context (i.e., free *vs.* forced choice).

Which brain systems mediate the effects of free *vs.* forced choice on reward processing? Neurophysiological and functional imaging studies in humans have shown that the processing of reward outcomes involves a network of brain regions, including the striatum, insula, medial prefrontal cortex, and hippocampus (*31–34*). These brain regions are also implicated in multiple aspects of reward learning and value-based decision-making by processing outcome feedback and updating subjective value estimates *through* RL mechanisms (*35–38*). Notably, the dopaminergic system plays a central role in these processes by signaling reward prediction errors (*22, 24, 39*). Interestingly, regions such as the striatum and the pre-supplementary motor area (pre-SMA)—both associated with voluntary action and self-initiated movement—are also involved in reward processing (*32, 40–44*). We, therefore, hypothesized that the brain regions engaged in both reward processing and voluntary action underpin the effect of choice context (free *vs.* forced) on feedback processing. Supporting this view, several functional magnetic resonance imaging (fMRI) studies have reported that reward-related brain regions are differentially activated depending on whether participants were allowed to choose freely or required to follow imposed options (e.g., instrumental *vs.* Pavlovian learning) (*22, 45, 46*). However, the detailed neural dynamics underlying the interplay between reward processing and choice opportunities remain poorly understood.

To investigate the neural dynamics associated with reward processing and choice opportunities, we conducted magnetoencephalography (MEG) recordings while participants performed a probabilistic reward learning task. Choice contexts were manipulated by allowing participants to choose from multiple options or imposing a single option upon participants (i.e., free vs. forced choice). This task design is well-established for examining the psychological and neural processes affected by perceived control in humans and animals (*45, 47–49*). MEG can measure whole-brain activity with a high temporal resolution (∼100 ms), enabling us to tap into the fast brain dynamics that unfold throughout decision processes (*50–52*). Furthermore, recent advances in MEG measurement and analysis facilitate reliable detections of neural signals originating from the deep brain regions, such as the basal ganglia and medial temporal lobe (*53–59*), which are areas of particular interest in the present study. We specifically investigated whether and in which brain regions MEG signals are modulated by choice context (i.e., free *vs.* forced choice) and reward processing. First, we examined the effects of choice contexts on spatiotemporal patterns of neural activity using the Hidden Markov Model (HMM), which can probe fast whole-brain dynamics in a data-driven manner and determine whether certain brain states are preferentially associated with the free- *vs.* forced-choice condition. Based on prior work indicating the widespread influence of free choice on various brain functions related to motivation and cognition (*60*), we posited that free choice instantiates system-wide brain states manifested as whole-brain activity patterns. Second, we employed an RL model to estimate the reward prediction error based on the participants’ choice behavior and related it to trial-to-trial MEG responses. We used a source-reconstructed (via beamforming) MEG time series to identify local brain activation modulated by reward prediction errors and choice contexts. Third, we performed a time-frequency analysis to assess how the task variables modulated oscillatory neural activity. This allowed us to identify the specific frequency band (within our scope of 1–45 Hz following previous studies (*50, 51, 61*)) in which the processing of choice contexts and outcome feedback operates. Finally, we investigated the link between subjective ratings related to the sense of control and neural data; we found that the variables derived from the RL model were associated with a sense of control over the outcome.

## Results

### Behavioral results: general aspects

Thirty-four healthy young adults performed a probabilistic reward learning task. They learned to choose the option with a higher expected value while undergoing MEG recordings (**Fig. 1A**, see **Methods** for details). To experimentally manipulate the sense of control, we introduced two choice contexts: free choice and forced choice. In the free-choice condition, participants could freely choose between two options, whereas in the forced-choice condition, they were required to select one of the two options assigned by the computer. The two conditions were matched as much as possible regarding trial structures, visual appearances, and probabilities of obtaining reward outcomes. At the end of each block, we assessed subjective ratings related to the participants’ sense of control by asking how well the participants could pull the card as they wished, using a five-point rating scale (**Fig. 1B**). The participants’ choice behaviors indicated that feedback-based learning occurred during the task. In the first trial of a block, the proportion of choosing the higher-value option was 47.5 ± 8.65% (mean ± standard deviation across participants), which was not different from the chance level (*P* = 0.097, signed-rank test *vs*. 50%). In the last trial of the blocks, the proportion of choosing the higher-value option was 68.8 ± 15.0% (25–0% condition: 70.8 ± 23.7%; 50–25% condition: 68.4 ± 21.4%; 75–50%: 67.2 ± 23.0%), which was better than chance (*P* = 3.76 × 10^-6^, signed-rank test *vs.* 50%) and that of the first trial (*P* = 6.38 × 10^-6^, signed-rank test). Thus, the participants learned about a higher expected value option through outcome feedback. We also confirmed that participants obtained the reward outcome similarly between the free- and forced-choice conditions (41.1 ± 4.13% and 41.5 ± 1.07% in the free- and forced-choice conditions, respectively; *P* = 0.573, signed-rank test) and. The participants responded on average in 813 ± 297 ms in the free-choice conditions, which was greater than in the forced-choice conditions (685 ± 158 ms) (*P* = 0.002, paired t-test).

**Fig. 1.**
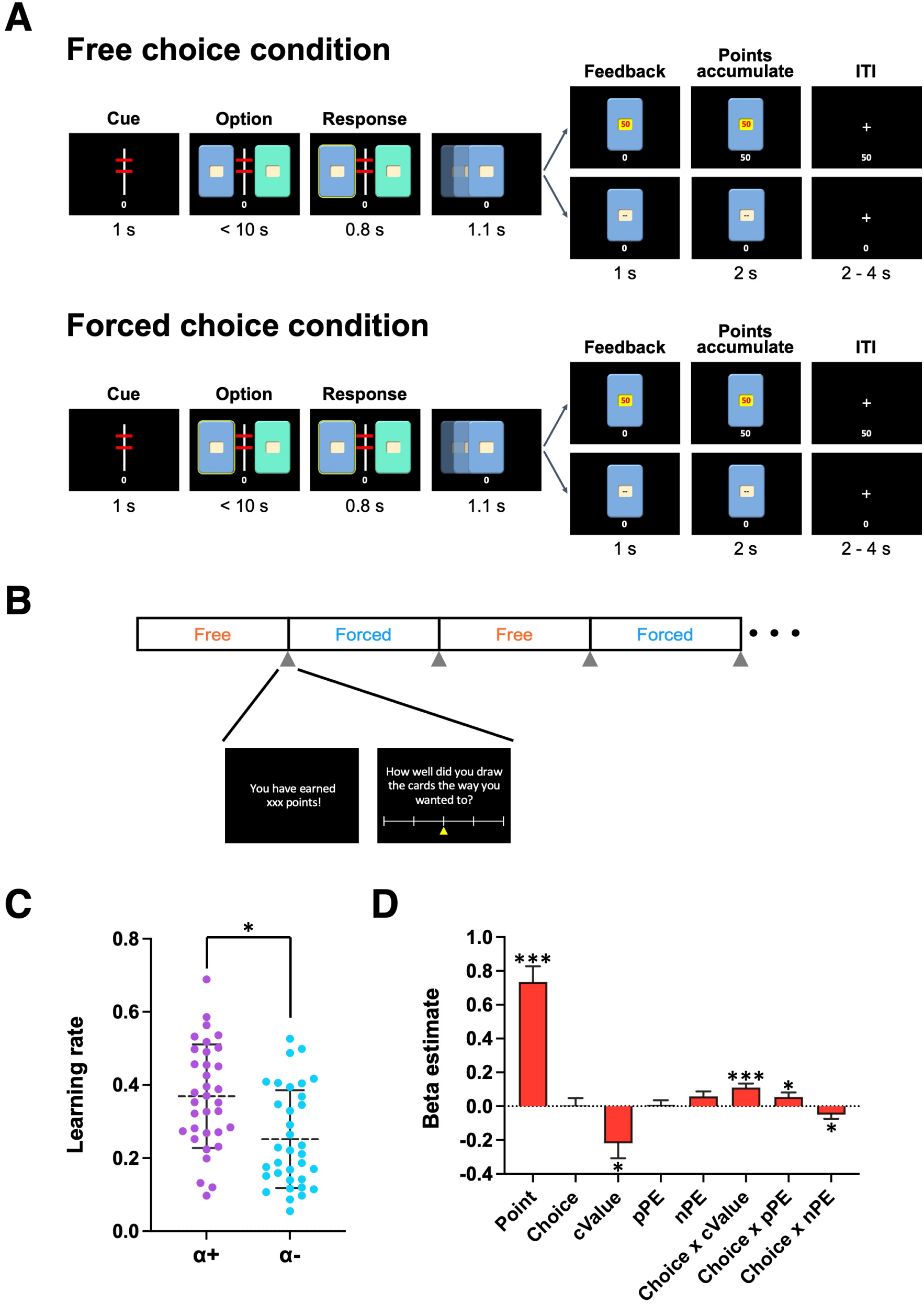
Task design and behavioral results. **(A)** Events in the free- and forced-choice conditions. Participants were free to choose a card to obtain points while estimating the reward probabilities of two differently colored cards (free-choice condition). In the control condition, participants were forced to select a card framed in yellow by the computer (forced choice). **(B)** Sequence of the free- and forced-choice blocks. The winning probabilities of the two cards were set from three probability combinations (25–0%, 50–25%, 75–50%) in each block and pseudo-randomly changed between blocks. The triangles indicate the timing at which the number of points earned in the previous block was presented, and the subjective rating related to the sense of control (asked by a probe question: “How well did you draw the cards the way you wanted to?”) was assessed. **(C)** Learning rates for the positive and negative prediction errors in the free-choice condition. **(D)** Beta estimates calculated using linear mixed-effects model analysis of the subjective ratings in relation to reinforcement variables and choice contexts.

### Behavioral results: computational models

To quantify the learning process, we applied RL models based on Q-learning to the behavioral data (*21, 62, 63*). In Q-learning, the value of an action (Q value) is updated trial-by-trial according to a prediction error, which is the difference between the expected values and the outcome feedback. We built eight Q-learning models, which varied according to whether they assumed (i) a symmetrical update of the Q value or asymmetrical updating between positive and negative prediction errors, (ii) forgetting the Q value for the unchosen action, and (iii) choice perseveration (Collins et al., 2017; Sugawara and Katahira, 2021; Suzuki et al., 2021; see **Methods** for details). By fitting the models to the participants’ trial-by-trial choices in the free-choice conditions, we were able to estimate reinforcement variables in the free-choice conditions (**Supplementary Table 1)** and then determined the best-fit model using the widely applicable information criterion (WAIC) and Akaike weight. We also estimated reinforcement variables in the forced-choice condition using the same Q-learning model used in the free-choice condition (**Supplementary Table 2**). We found that the model incorporating asymmetrical updating, forgetting, and choice perseveration showed the best fit to the choice data (**Supplementary Fig. 1**). The Akaike weight of the best-fit model was 0.9999, indicating a high relative likelihood of the best-fit model among eight candidate models.

Next, we investigated whether the degree to which participants updated the action values differed between positive and negative feedback conditions. To do this, we compared learning rates in the free-choice conditions between positive and negative prediction errors, and found that the learning rate for positive prediction errors (*α*^+^= 0.369 ± 0.142) was greater than that for negative prediction errors (*α*^−^ = 0.252 ± 0.134; *P* = 2.29 × 10^-4^ by the signed-rank test; **Fig. 1C**). However, the learning rate in the free-choice condition for positive prediction errors was significantly correlated with that for negative prediction errors (Spearman’s r = 0.443, *P* = 0.0092) and did not indicate that the participants who learned the correct options from the positive feedback did not learn from negative feedback at all. In the forced-choice conditions, the learning rate for positive prediction errors (*α*^+^= 0.281 ± 0.024) was greater than that for negative prediction errors (*α*^−^ = 0.173 ± 0.012; *P*= 3.65 × 10^-7^ by the signed-rank test) and significantly correlated with that for negative prediction errors (Spearman’s r = 0.508, *P* = 0.0025). These findings of a greater learning rate in free-choice conditions for positive prediction errors are consistent with those reported by previous studies that used similar tasks (*29, 64*).

We examined the relationship between the trial-wise Q values and reaction times in the free-choice condition. In value-based decision-making between two options, choice difficulty can be probed by the absolute difference in Q values between the options (e.g., a more considerable difference indicates an easier decision). Analysis revealed that the reaction time in the free-choice condition decreased as the absolute difference in the Q values between the two options increased (linear mixed-effects model analysis, *β* = –0.113, *t*_4698_ = –7.25, *P* = 4.78 ×10^-13^), linking faster reaction times with easier value-based decisions (*65*). In the forced-choice condition, the reaction time decreased as the absolute difference in Q values between the two options increased (linear mixed-effects model analysis, *β* = -0.092, *t*_4660_ = -4.79, *P* = 1.72 ×10^-6^).

Next, we used linear mixed-effects model analysis to investigate whether the subjective ratings related to the sense of control were affected by differences in choice conditions using Q values and prediction errors (positive and negative) (**Fig. 1D**). We identified a significant interaction between the choice context and the Q value of the option that was chosen immediately before the subjective rating (*β* = 0.110, *t*_1162_ = 4.50, *P* = 7.35 ×10^-6^). We also identified significant interactions between the choice contexts and the positive prediction errors (*β* = 0.055, *t*_1162_ = 2.03, *P* = 0.0424) and between the choice contexts and the negative prediction errors (*β* = -0.050, *t*_1162_ = -2.10, *P* = 0.0361). Collectively, these results suggest that RL model-derived variables were associated with the participants’ sense of control over the outcome.

### MEG results: whole-brain dynamics

We next investigated how the brain responded to the choice contexts, examining the whole-brain dynamics of MEG activity. We performed HMM analysis using the parcellation method proposed by Colclough et al. (*66*), which identified 39 brain parcels from resting-state independent-component-analysis (ICA) decomposition of fMRI data from 200 subjects of the Human Connectome Project. This method has been applied to MEG studies to explore whole-brain dynamics underlying cognitive functions (*50, 51*). In brief, this data-driven method allowed us to estimate brain states using the amplitude envelope of MEG data in the 1–45 Hz frequency band. Note that HMM requires the number of states (*K*) to be pre-specified. We performed an HMM analysis with a range of *K* values (from 4 to 6), similar to previous studies (*50, 51*), and ensured that our findings were robust, irrespective of the number of states. **Fig. 2A** shows the four estimated brain states of whole-brain dynamics. We calculated task-related changes in brain states using a general linear model (GLM) framework (resulting in “task-evoked occupancy”; see **Methods**). **Supplementary Fig. 2** shows the brain state dynamics (the time course of the task-evoked occupancy) of the constant effect regardless of the blockwise or trial-wise variables in each state from action selection to outcome feedback, thus depicting the event-dependent modulation profile. **Fig. 2B** shows the brain state dynamics, contrasting the free- and forced-choice conditions (free > forced). As we obtained a similar tendency for brain state dynamics with a range of *K* values (from 4 to 6), we report the results for *K* = 4 in the main text (**Supplementary Fig. 3** shows the results with other *K* values). Estimated brain state 2 showed a higher task-evoked occupancy throughout the free- *vs.* forced-choice condition (*P* = 0.002, corrected for time points and states, permutation test). This brain state was characterized by an increase in the mean amplitude envelope in the frontal part of the brain.

**Fig. 2.**
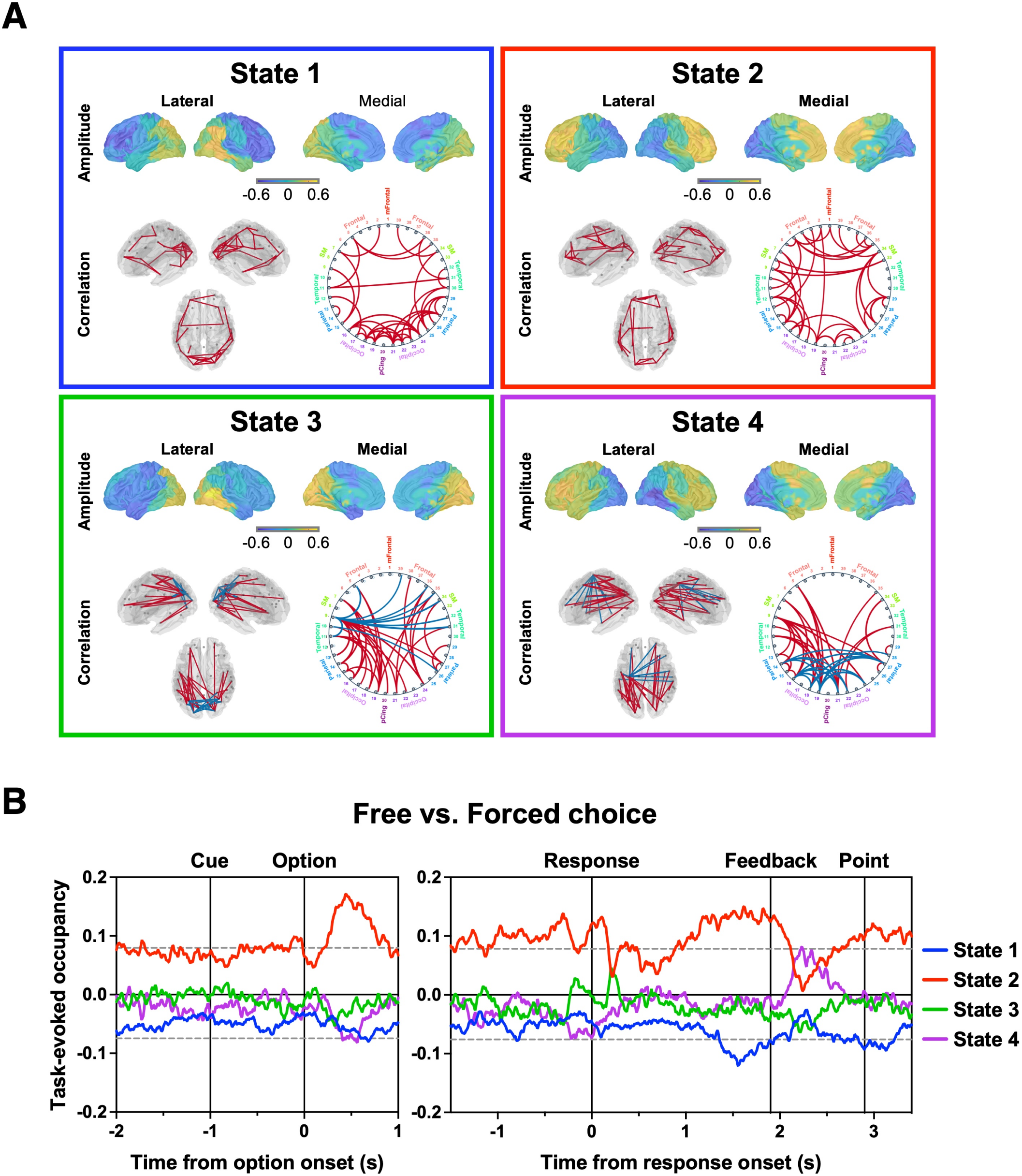
Whole-brain dynamics results. **(A)** Brain states identified using Hidden Markov Modeling in the 1–45 Hz frequency band. Power amplitude maps and correlation maps between brain parcels are displayed for the four states. The correlation networks only show high-valued connections (top 5%). In the circular plots, each numbered dot represents one brain parcel. mFrontal: media frontal, pCingulate: posterior cingulate, SM: sensorimotor cortex **(B)** Time-course of task-evoked occupancy in each brain state from the action selection to outcome feedback contrasting the free- and forced-choice conditions (free > forced). Thin dotted horizontal lines indicate threshold values corresponding to *P* = 0.05 (cluster-based permutation test).

We found another state (state 4) associated with the free-choice condition (*P* = 0.012, corrected for time points and states, permutation test), showing a transient increase in task-evoked occupancy at the timing of outcome feedback (peaking approximately 330 ms after the onset of feedback). This brain state was also characterized by an increase in the mean amplitude envelope in the frontal part of the brain, but with hemispheric asymmetry in the power correlation (**Fig. 2A**). To rule out the possibility that the observed difference between free- and forced-choice condition merely reflected the effect of choice difficulty, we performed an additional analysis controlling for trial-wise reaction time. Results remained significant for the timing of task-evoked occupancy in the two states, thus indicating that this finding may not be attributable to choice difficulty (**Supplementary Fig. 4**).

To examine whether the patterns of state transitions derived from the HMM differed between the free- and forced-choice conditions, we calculated the transition probabilities between the states from time *t*-1 to *t* immediately after outcome feedback (0–500 ms after the onset of feedback) (**Supplementary Fig. 5**). This analysis revealed a greater transition probability from state 2, which included a higher task-evoked occupancy throughout the free- *vs.* forced-choice conditions, to state 4, which showed a transient increase in task-evoked occupancy at the time of outcome feedback in the free-choice condition than in the forced-choice condition (*P* < 0.001, permutation test). Collectively, these results suggested that at least two brain dynamics unfold between action selection and feedback processing in the free-choice condition, with sustained dynamics throughout the trials and transient dynamics upon receiving outcome feedback.

As an exploratory analysis, we next performed inter-individual correlation analyses for each brain state and tested whether the learning rates for positive and negative prediction errors (α⁺ and α⁻), and their difference, were associated with task-evoked occupancy contrasting the free-choice and forced-choice conditions. For this analysis, we focused on the pre-feedback period (0–500 ms before the onset of feedback) and feedback period (0– 500 ms after the onset of feedback) because individual differences in the preparatory processing of upcoming feedback and subsequent feedback processing should contribute to individual differences in the learning rates (Matsumoto et al., 2022). **Supplementary Tables 3 and 4** show the inter-individual correlations for each brain state. Interestingly, in brain state 4, which was characterized by an increased mean amplitude envelope in the frontal regions and a transient increase in task-evoked occupancy at the time of outcome feedback, α⁻ was negatively correlated with the task-evoked occupancy contrasting the free-choice and forced-choice conditions during the pre-feedback period (Spearman’s ρ = −0.472, *P* = 0.0048). No significant correlations were observed for the other brain states or during the feedback period (**Fig. 3**). The difference in learning rates (α⁺ − α⁻) was positively correlated with the same occupancy contrast (Spearman’s ρ = 0.347, *P* = 0.0446). Although the number of participants was small for inter-individual correlation analyses, these findings raise the possibility that preparatory neural states preceding feedback may contribute to individual differences in learning rates, particularly in the context of free choice. Notably, participants who exhibited an optimistic learning bias, as reflected by reduced learning from negative outcomes in the free-choice condition, showed greater task-evoked occupancy of brain state 4 in the free-choice condition than in the forced-choice condition.

**Fig. 3.**
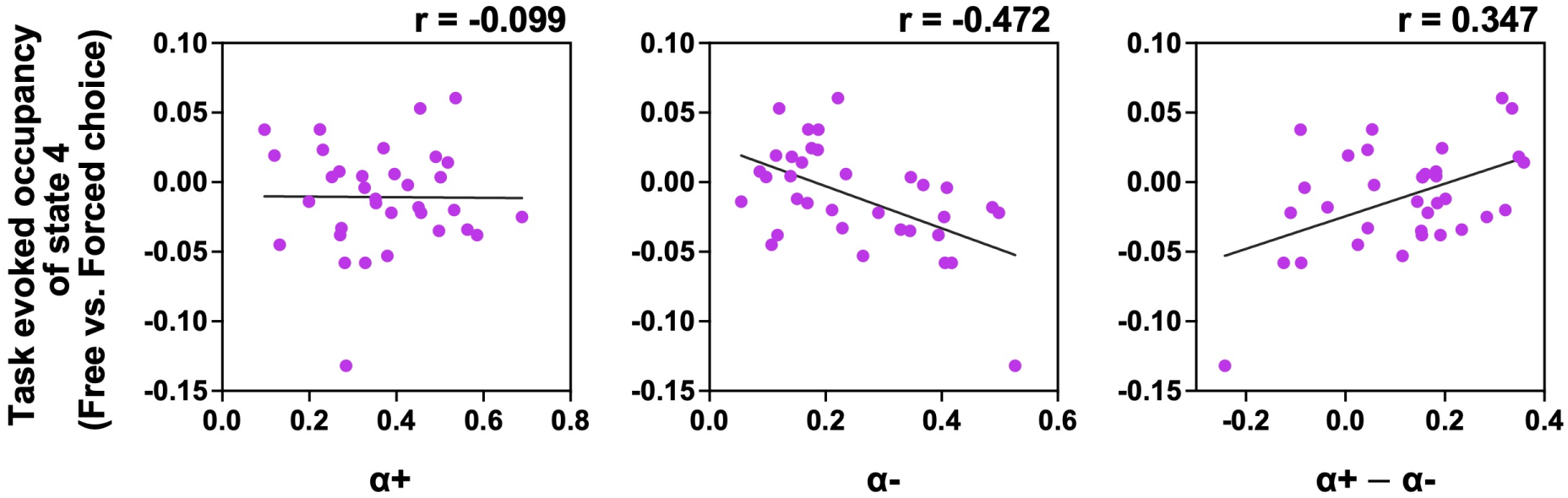
Scatterplots of correlation coefficients between learning rates (α) and task-evoked occupancy contrast (free *vs.* forced) during the pre-feedback period calculated for state 4 in the 1–45 Hz MEG signals.

To explore frequency specificity, we next performed HMM analysis using the amplitude envelope of MEG data within conventional frequency bands (1–4 Hz(delta), 4–8 Hz (theta), 8–13 Hz (alpha), and 15–35 Hz (beta) Hz). In contrast to the temporal profile in the wideband (1–45 Hz), which was sustained and had a higher task-evoked occupancy in the free- *vs.* forced-choice comparison, the temporal profile in each frequency band was modulated to a greater extent by task events, maintaining a trend for higher task-evoked occupancy in the free- *vs.* forced-choice comparison (**Supplementary Fig. 6–9**). We next tested whether learning rates for positive and negative prediction errors (α⁺ and α⁻), and their difference, were associated with task-evoked occupancy contrasting the free-choice and forced-choice conditions during the pre-feedback period (0–500 ms before the onset of feedback). In brain state 3, derived from MEG data in the 8–13 Hz (alpha) band, characterized by an increased mean amplitude envelope in the frontal regions and a transient increase in task-evoked occupancy at the time of outcome feedback, α⁻ was negatively correlated with this task-evoked occupancy contrast (Spearman’s ρ = 0.455, *P* = 0.0069); no significant correlations were observed for other brain states or frequency bands (**Supplementary Fig. 10 and Supplementary Table 5**).

### MEG results: source-reconstructed MEG responses

Based on a previous study suggesting that free choice was sensitive to positive prediction errors (*28*), we applied a GLM that included the choice context (free *vs.* forced) and prediction error (positive vs. negative) to account for the source-reconstructed whole-brain MEG responses (**Supplementary Table 6**). This analysis used beamforming to localize power changes in the broadband 1–45 Hz frequency range. We were mainly interested in the 100–500 ms time period after the onset of feedback. We first identified a greater modulation of MEG responses in the free-choice condition relative to the forced-choice condition in the anterior hippocampus, which exhibited free-choice-related MEG responses peaking at approximately 470 ms after the onset of feedback (*x* = 30, *y* = −11, *z* = −37; *P* = 0.0002, voxel-wise FWE corrected across the whole brain, cluster size = 76 voxels; **Fig. 4A**). Furthermore, we found that in the dorsal striatum, a brain region previously implicated in reward processing, there was a greater modulation of the MEG response to positive prediction errors peaking at approximately 275 ms after the onset of feedback in the free-choice condition than in the forced-choice condition (*x* = 15, *y* = 14, *z* = 13; *P* = 0.0002, voxel-wise FWE corrected across the whole brain, cluster size = 29 voxels; **Fig. 4B**). In contrast, the anterior striatum did not show differential effects of negative prediction error on MEG responses, representing between the free- and forced-choice conditions (*P* > 0.579, voxel-wise FWE corrected across the whole brain).

**Fig. 4.**
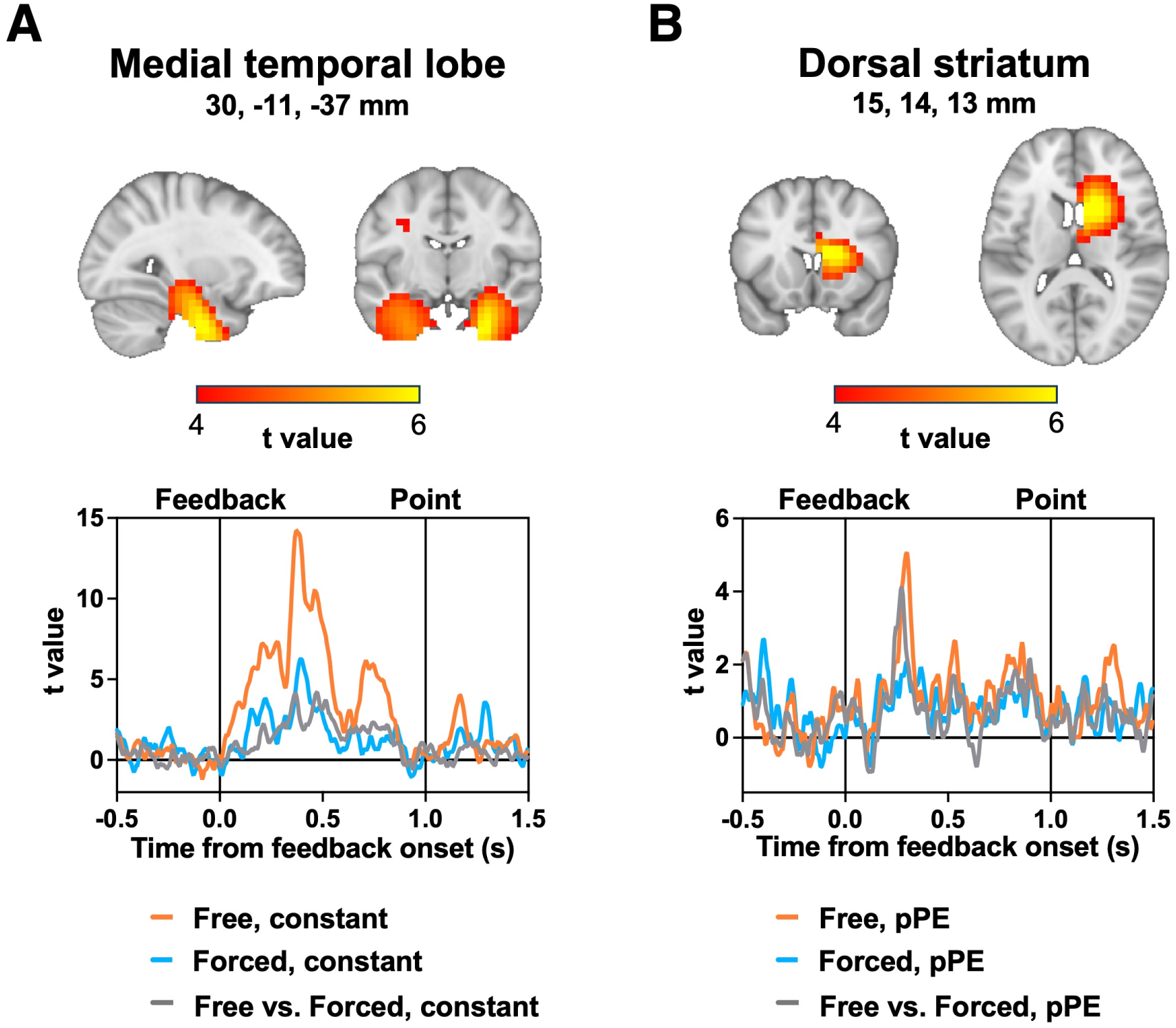
Brain regions exhibiting differential responses between free- *vs.* forced-choice conditions during the feedback period. Responses in the medial temporal lobe **(A)** differed between the two conditions. In the dorsal striatum **(B)**, activation specifically correlated with the positive prediction error and also showed a significant difference between the two conditions. Peak Montreal Neurological Institute coordinates given are of local maxima. pPE: positive prediction error (PE).

We performed a region of interest (ROI) analysis using the same GLM, focusing on brain areas (the anterior hippocampus, posterior hippocampus, anterior striatum, pre-supplementary motor area (pre-SMA), anterior insula, inferior parietal lobule, precuneus, and ventromedial prefrontal cortex, see **Supplementary Fig. 11**) previously implicated in processing prediction error (*32*) (**Supplementary Fig. 12**). In the anterior hippocampus, and anterior striatum, we confirmed a similar modulation of MEG responses as those obtained from the above whole-brain analysis. We also observed a greater modulation of the MEG responses in the free-choice condition than in the forced-choice condition in the posterior hippocampus, anterior insula, inferior parietal lobule and ventromedial prefrontal cortex, and a greater modulation of the MEG response to positive prediction errors in the free-choice condition than in the forced-choice condition in the pre-SMA and anterior insula.

To exclude the possibility that the observed difference between free- and forced-choice condition merely reflected the effect of reaction time, we next performed an additional analysis that controlled for trial-wise reaction time. Results remained significant in that there was greater modulation of the MEG response in the hippocampus in the free-choice condition than in the forced-choice condition (*x* = 25, *y* = −11, *z* = −42; *P* = 0.0002, voxel-wise FWE-corrected across the whole brain, cluster size = 36 voxels; **Supplementary Fig. 13A**). Results also remained significant for the greater modulation of the MEG response in the striatum to positive prediction errors in the free-choice condition than in the forced-choice condition (*x* = 15, *y* = 14, *z* = 13; *P* = 0.0002, voxel-wise FWE-corrected across the whole brain; cluster size = 41 voxels; **Supplementary Fig. 13B**). Collectively, these results suggested that this finding may not be attributable to task difficulty.

Trial-wise estimates of prediction error were strongly correlated with a binary variable coding the type of feedback (i.e., 1 for a reward and 0 for a no-reward outcome; Pearson’s r = 0.840, median across participants). This made it difficult to distinguish the effects of prediction errors (i.e., parametric effects) from those of reward *vs.* no-reward outcomes (i.e., categorical effects). However, in the anterior striatum, we observed numerically greater responses to positive reward prediction errors than to those observed according to the binary variable coding feedback type (i.e., reward *vs.* no reward) (**Supplementary Fig. 14**).

### MEG results: time-frequency analysis

The results presented above are based on broadband MEG activity (1–45 Hz). To examine whether specific frequency bands were involved in the processing of task-related information (i.e., choice contexts and prediction errors), we performed a time-frequency analysis in the regions in which we observed task effects in source-reconstructed MEG responses. This analysis revealed stronger (free *vs*. forced choice) modulation of time-frequency responses after outcome feedback in the anterior hippocampus (**Fig. 5A**), characterized by marked increases around the delta (∼1–4 Hz) and theta (∼4–8 Hz) band powers in the time period of 0–500 ms after the onset of feedback. Furthermore, we found a greater (free *vs.* forced choice) modulation of the time-frequency response proportional to the positive prediction error in the anterior striatum (**Fig. 5B**), characterized by an increase in the beta band (specifically in 20–30 Hz) power in the time period of 0–500 ms after the onset of feedback.

**Fig. 5.**
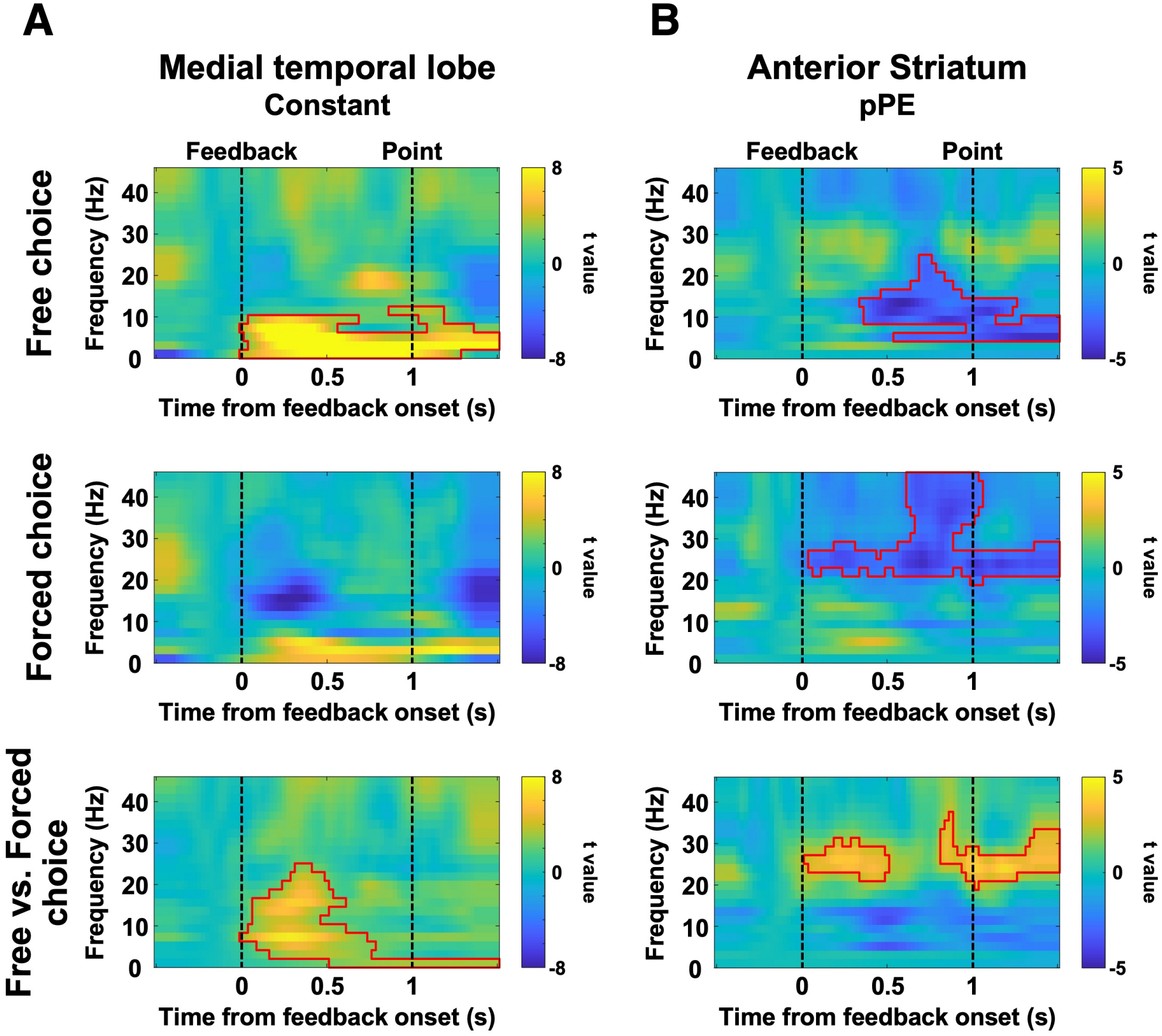
Temporal frequency analysis. (A-B) Mean spectrogram plot of the anterior hippocampus (A) activity during the feedback period in the free- and forced-choice conditions and their differences. (B) Mean spectrogram plot of the anterior striatum activity correlated with the positive prediction errors during the feedback period in the free- and forced-choice conditions and their differences. Red contours outline clusters with *P* < 0.05, as determined by the two-dimensional (2D) cluster-based permutation test. pPE: positive prediction error.

Since the subjective rating related to the sense of control showed the interaction between the choice contexts and the Q value of the option that was chosen immediately before the subjective rating (**Fig. 1D**), we performed a time-frequency analysis to study the relationship between the Q value of the chosen option and activation in the pre-SMA, which has been previously reported to code the Q value of the chosen option before action execution (*26, 31*). Around the timing of the action execution (approximately –1500 ms to 0 ms relative to the response onset), we observed a greater (free *vs*. forced choice) modulation of time-frequency responses proportional to the Q value of the chosen option in the pre-SMA (**Fig. 6**), characterized by marked increases around the delta (∼1–4 Hz) and theta (∼4–8 Hz) band powers. To exclude the possibility that the observed difference between the free- and forced-choice conditions merely reflected the effect of reaction time, we finally performed an additional analysis that controlled for trial-wise reaction time. We observed a similar significant pre-SMA activity correlation with the chosen action values (cValue), contrasting the free- and forced-choice conditions when the effect of reaction time was removed by regression (**Supplementary Fig. 15**).

**Fig. 6.**
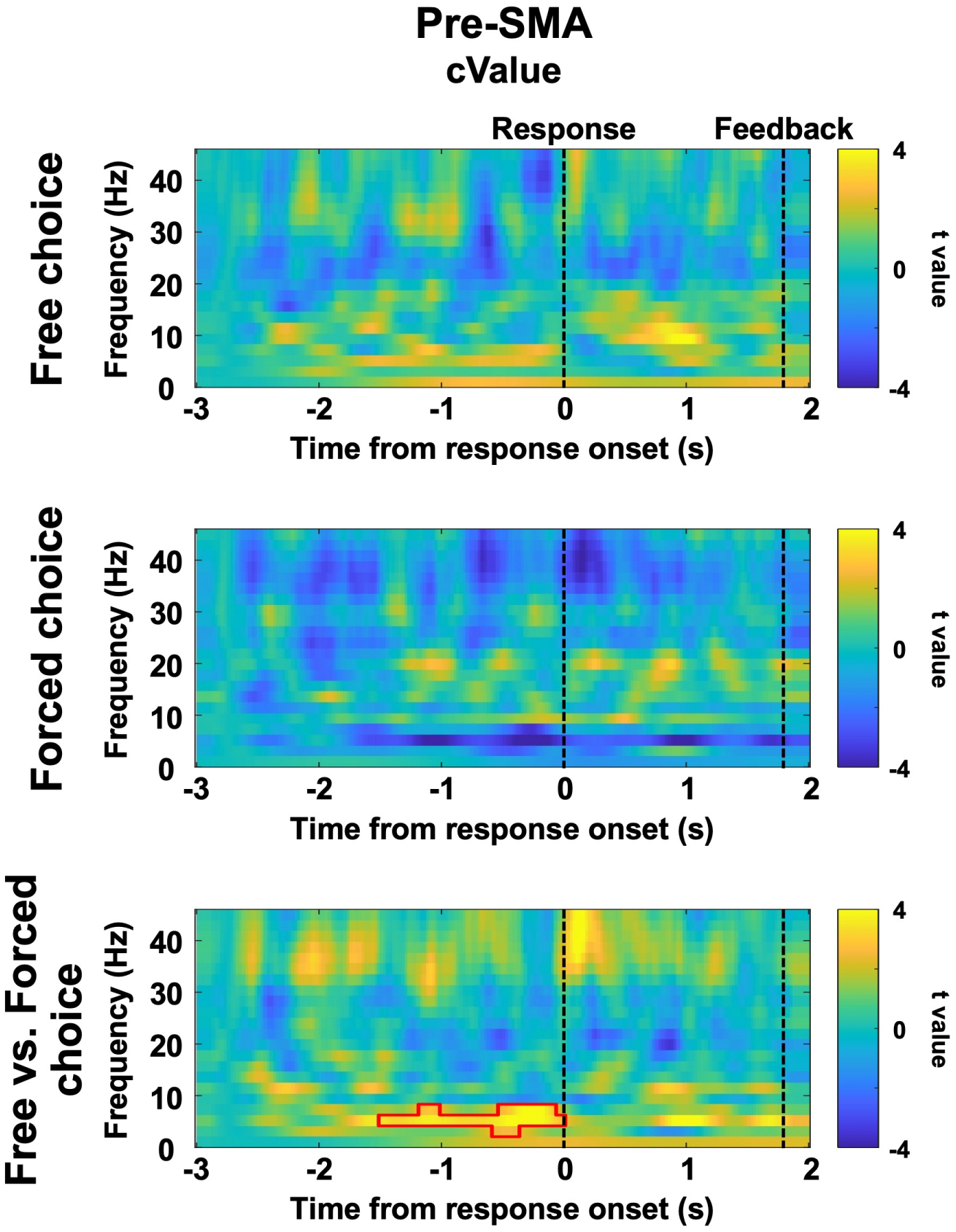
Temporal frequency analysis. Mean spectrogram plot of the pre-SMA activity correlated with the chosen action values (cValue) during the action-execution period in the free- and forced-choice conditions and their differences. Red contours outline clusters with *P* < 0.05, as determined by the two-dimensional (2D) cluster-based permutation test. cValue: chosen action value.

## Discussion

This study aimed to elucidate the neural dynamics associated with reward processing during a free-choice task. By applying HMM-based analysis to MEG data in the wideband frequency band (1–45 Hz), we found that large-scale brain states were preferentially associated with the free (*vs.* forced) choice condition. Notably, these brain states exhibited distinct temporal characteristics, with one state being sustained throughout the free-choice trials and the other showing a transient increase at the time of outcome feedback. MEG source-localized activity in the dorsal striatum was more strongly associated with positive reward prediction errors in the free-choice condition than in the forced-choice condition. Furthermore, activity in the pre-supplementary motor area (pre-SMA) during the period spanning action preparation to outcome feedback was greater in the delta/theta bands during the free-choice condition and was associated with the value of the chosen action. Importantly, the chosen-action value and reward prediction errors showed an interaction between choice context and subjective sense of control, linking computational value representations to the subjective experience of control. Together, these findings suggest that a sense of control during reward-based learning is related to the interplay between action selection, reward prediction errors, and action-value representations across distinct, temporally evolving whole-brain dynamics. More broadly, our findings provide a potential bridge between previous human neuroimaging studies that offer broad spatial coverage but limited temporal resolution and electrophysiological studies that provide high temporal resolution but often lack whole-brain coverage.

The neural basis of the sense of control is an important topic in neuroscience. One of our objectives was to examine how neural dynamics during reward-based learning are modulated by the opportunity to choose, which is closely related to a sense of control. We adopted a free vs. forced-choice task design previously used in psychology and neuroscience (*28, 29, 49*). Earlier research using similar paradigms has repeatedly shown that merely providing choice opportunities to an agent enhances motivation and cognition, for instance, boosting learning and memory performance (*16, 67*). Neurally, widespread cortical and subcortical regions exhibit greater activation when an agent makes free *vs.* forced decisions (*43, 68*). Accordingly, we hypothesized that choice context (i.e., free vs. forced choice) modulates neural dynamics at the whole-brain scale. We tested this hypothesis using HMM and found that certain brain states were preferentially associated with the free-choice condition. These brain states were characterized by relative increases (compared with the forced-choice condition) in 1–45 Hz broadband power in the anterior parts of the brain, which encompassed the frontostriatal circuit, which is broadly consistent with recent fMRI studies reporting that free choice induces greater activation in the frontostriatal regions (*43, 69, 70*). Importantly, we identified at least two distinct brain states, both associated with free choice but with different temporal patterns: one state showed tonically elevated task-evoked occupancy during the free-choice condition, whereas the other showed a transient increase in task-evoked occupancy after outcome feedback (peaked around 250–300 ms). When investigating inter-individual correlations in HMM-derived brain states and behavioral learning rates, we found that the task-evoked occupancy contrasting the free- and forced-choice conditions for one brain state was negatively correlated with the learning rate for negative prediction errors (α⁻), one of the reinforcement learning parameters. We observed a similar result in our supplementary analysis focusing on the 8–13 Hz (alpha) band (**Supplementary Fig. 10**). Although the sample size was too small to draw firm conclusions from inter-individual correlation analysis, this finding suggests that the observed brain state may reflect processes related to feedback-based learning rather than merely a non-specific increase in arousal. These findings highlight the utility of HMMs for characterizing multiple distinct whole-brain dynamics at a fine temporal resolution (in the order of a few hundred milliseconds) and provide clues to the neural mechanisms underlying the free-choice premium. Free choice may influence the preparatory neural state preceding feedback, thereby modulating how strongly subsequent feedback is incorporated into value updating. Probing fast whole-brain neural dynamics would be challenging in other modalities such as fMRI (because of the limited temporal resolution due to the sluggish nature of hemodynamic responses) and intracranial electrophysiological recordings (because of difficulties in whole-brain coverage).

While HMM analysis provides unique views on neural dynamics that are defined based on large-scale brain networks, it relies on coarse-grained parcellation of brain regions. To complement the results obtained by the HMM, we also examined the local brain responses derived from the source-reconstructed MEG time series. This analysis revealed that MEG responses were associated with reward prediction errors, particularly under free-choice conditions. Reward prediction errors play a crucial role in feedback-based reward learning. Blood oxygen level-dependent (BOLD) responses were found to covary with reward prediction errors in the human striatum (*22, 71*) and other regions (*32*) in several studies. These findings are supported by direct electrophysiological studies in humans and animals that have shown that neuronal responses in the dopamine system resemble prediction error signals, as hypothesized by the RL theory (*33, 72, 73*). Electromagnetic responses corresponding to reward prediction errors have also been reported (*74, 75*). For example, an early study using a probabilistic reward task (a gambling task that did not involve feedback-based learning) reported that MEG responses scaled to reward prediction errors (*75*). Similarities between the electromagnetic responses to reward prediction errors and more general feedback-related brain responses (e.g., feedback-related negativity). Driven by these notions, we focused primarily on this time window and found that MEG responses covaried with trial-to-trial reward prediction errors in the dorsal striatum. Importantly, we also observed prediction error-related MEG responses over an extended period, for instance, ∼500 ms after feedback (**Fig. 4B and Supplementary Fig. 12**). This is consistent with recent human MEG data, as well as monkey electrophysiological studies reporting reward prediction error-related modulations of neural activity and beta band activity in local field potentials around 500 ms after feedback (*33, 73*). Theoretically, the computation of the reward prediction error requires a comparison between the reward outcome and reward expectation. The reward prediction error-related MEG responses at prolonged periods may reflect these computational processes (*31*), although this should be empirically tested in future research.

Notably, recent theoretical and empirical research related to reinforcement has emphasized the functional dissociation between positive and negative reward prediction errors (*33, 72, 76*). Distinct representations of positive and negative prediction errors enable adaptive learning in both appetitive and aversive contexts and allow the representation of complex information, such as probability distributions of expected rewards (*77–80*). This is the first study to demonstrate distinct MEG responses (beta band oscillations (15–35 Hz)) to positive and negative prediction errors, specifically in the dorsal striatum. Our findings in the dorsal striatum are noteworthy. First, while whole-brain analysis revealed a greater (free *vs.* forced choice) modulation of MEG responses in the dorsal striatum to positive prediction errors but not to negative prediction errors, a post-hoc region-of-interest (ROI) analysis showed that the anterior striatum responded to both positive and negative prediction errors under free-choice conditions. This is in agreement with evidence from previous animal studies showing that striatal neurons respond to both types of prediction errors (*72*). Our present finding that the time-frequency response in the anterior striatum was proportional to the positive prediction error (**Fig. 5B**) was also in line with a previous study showing that changes in beta band oscillations (15–35 Hz) after the outcome of the animal’s choice encode the prediction errors of action values (*73*). Second, although detecting MEG signals from the basal ganglia has traditionally been considered challenging owing to its depth and anatomical microstructure, recent studies have reliably probed task-related MEG signals originating from deep sources, including the striatum and other regions such as the ventromedial prefrontal cortex and hippocampus (*53–59, 81, 82*). Although the orientation of neurons in the striatum is largely random, the distribution of dopaminergic projections differs along the dorsolateral–ventrolateral and anterior–posterior axes (*83*), which may lead to bias in the net electric field at the level of the striatum. Our study supports the accumulating evidence on the effectiveness of MEG in investigating deep-brain region functions. Third, fMRI studies have often reported value-related BOLD responses specifically in the ventral striatum (*36, 37*). However, a closer look at previous research revealed that many fMRI studies have reported reward-related activation in the dorsal striatum (*22, 32, 71, 84*). Moreover, animal studies based on electrophysiological recordings have shown the important role of the dorsal striatum in value processing, particularly when the value is related to action and motor responses (*23, 73, 85, 86*). Considering these previous studies, we detected a peak response in the dorsal striatum, although investigating the functional dissociations within the striatal subdivisions was not within the scope of the present study.

Previous fMRI studies reported increased pre-SMA activation with free (*v*s. forced) choice (*43, 49*). Previous electrophysiological studies in humans and monkeys (*31, 42*) and fMRI studies (*26*) also noted that the action values may be represented in the pre-SMA. Therefore, we performed a time-frequency analysis of the MEG responses in the pre-SMA (**Fig. 6**). Consistent with the previous reports, we found that the delta (∼1–4 Hz) and theta band (∼4–8 Hz) powers around action execution were correlated with trial-wise estimates of the Q value of the chosen option in the free-choice conditions. Considering our behavioral results regarding the link between subjective rating and the Q value, the representation of the Q value of the chosen option in the pre-SMA may play a role in shaping the sense of control, but only when making free choices.

Greater MEG responses to the free-choice condition than to the forced-choice condition in a region of the hippocampus peaked approximately 470 ms after the onset of feedback (**Fig. 4A and Supplementary Fig. 12**). Consistent with these findings, time-frequency analysis revealed a marked increase in theta band power in the hippocampus. Our results are consistent with the notion that theta-band activity supports long-range interactions between distant brain regions and plays an important role in various cognitive functions (71–75). Notably, hippocampal response peaked slightly later following feedback than the responses observed in other regions and exhibited a second distinct peak at approximately 700 ms (**Fig. 4A and Supplementary Fig. 12**). These temporal characteristics raise the possibility that the hippocampus contributes less directly to value updating and instead reflects the subsequent processing or consolidation of the preceding action and its outcome. However, further studies are needed to determine the precise functional role of the hippocampus in the free-choice premium.

Our findings obtained by the free- *vs.* force-choice design can also be interpreted in relation to the sense of agency. The sense of agency is defined as the subjective feeling of control over one’s actions and the surrounding environment (*87–90*) and emerges from (action-contingent) sensory feedback, typically irrespective of whether the action is rewarded. However, recent studies on the sense of agency have increasingly focused on value-based decision-making and the reinforcement aspects of agency (*88*). The two concepts (i.e., sense of control and sense of agency) are partially overlapping, or even indistinguishable, considering the neural substrates of agency and control under RL frameworks. Recent studies on the computational modeling of the sense of agency are often grounded in Bayesian theories that focus on sensory and cognitive predictions (*91*). Although the exact formulations are different from those of the RL theories used in studies on the sense of control (*17, 18*), these classes of theories have substantial similarities in their roots. An integrated computational framework that entails both reward and sensory prediction errors may allow us to model the sense of control and agency on common ground (*92, 93*).

Elucidating the neural dynamics related to free choice may also contribute to understanding the atypical sense of control in psychiatric diseases. Well-documented examples include a decreased sense of control (e.g., learned helplessness) in major depressive disorders and delusional control beliefs in schizophrenia (*17, 18*). Overall, these studies have reported altered functional activation in clinical (and subclinical) populations in brain regions involved in perceived control and sense of agency (e.g., the striatum and hippocampus). Gambling disorder and obsessive-compulsive disorder (*71, 94, 95*) have also been the focus of recent research interest. Brain alterations related to reward-based learning and feedback processing have been detected in these disorders with the potential for differential involvement of positive and negative prediction errors (*71*). However, the findings from existing fMRI studies are mixed, warranting further examination of the neural mechanisms underlying pathological gambling and obsessive-compulsive behaviors. Converging evidence from multiple imaging modalities (e.g., fMRI and MEG) and integrating the data using modality-independent computational frameworks (*96*) may be a promising approach to deepen our understanding of the development of these pathologies, as well as other clinical symptoms related to deficits in value processing (*97, 98*).

This study had a few limitations. First, the greater prediction error-related MEG responses in the free vs. forced conditions could be attributable to several factors. One explanation is that the reward prediction error, particularly the positive one, is amplified under free-choice conditions compared with that under forced-choice conditions, leading to a greater update (i.e., assigning an additional bonus) to the option chosen by the agent than with the option that the individual was forced to choose (*27, 28*). An alternative explanation is that free choice enhances arousal and attentional states in general, resulting in greater neural responses to prediction errors irrespective of the amount of value update. If this is correct, the enhancement of neural responses to both positive and negative prediction errors under free-choice conditions would be expected. However, we observed enhanced MEG responses primarily for positive prediction errors. This may support the first explanation, although further studies are needed to clarify the possible asymmetric effects of free choice on the amplification of prediction error signals in the brain. Second, the behavioral task included an obvious visual confounder by highlighting the forced-choice option with a yellow frame, with no respective visual features in the free-choice trials. However, if the observed activity reflected only responses to the yellow frame, it would not be sufficient to explain value-related responses.

## Conclusion

In conclusion, the present MEG study revealed unique brain dynamics involved in the processing of action selection and outcome contingent on self-determined actions. On a whole-brain scale, we identified multiple types of brain states (i.e., sustained and transient) preferentially associated with free choice. On a local scale, we identified brain regions (e.g., the dorsal striatum) with MEG signals modulated by positive reward prediction errors and choice contexts. These responses were primarily observed 250–300 ms after outcome feedback but temporarily extended to later time periods (∼500 ms). Clarifying the detailed characteristics of neural dynamics related to reward-based learning and its modulation by choice opportunities may provide valuable insights into neural substrates for the sense of control and its relation to human well-being.

## Methods

### Participants

An *a priori* power analysis was performed to determine the sample size. Approximately 34 participants were required to detect an effect size of Cohen’s *d* = 0.5 (a two-tailed one-sample *t* test, with *α* = 0.05 and power = 0.80). Forty right-handed, healthy participants completed the experiment. Data from participants whose MEG raw data could not be processed with MaxFilter (*99*) (version 2.2) were excluded. The remaining 34 participants (15 female; mean age = 26 years, range 20–43 years) were included in the data analysis. All participants had normal or corrected-to-normal vision, no history of psychiatric or neurological disorders, reported having sufficient sleep the night before the experiment, and were not taking any medication that could interfere with cognitive performance during the MEG experiment. No participant underwent an MRI scan in the 2 days preceding the MEG session. All of the participants provided written informed consent according to the protocol approved by the Ethics Committee of the National Center of Neurology and Psychiatry.

### Probabilistic reward learning task

The experiment consisted of three recording sessions (approximately 10 min each), each with six free-choice and six forced-choice blocks. Each block included eight trials. At the beginning of the free-choice trial, a cue indicating the winning probabilities (signaled by two horizontal red bars) of the two cards was presented for 1 s (**Fig. 1A**), followed by two cards (the left-side card was always blue, and the right-side card was always green). Participants were required to select a card by pressing a button with their index or middle finger within 10 s. If a participant responded, a yellow frame was presented on the card selected by the participant for 0.8 s. The selected card then moved to the center of the screen over 0.1 s and remained there for 1 s. The entry “50” points (i.e., reward outcome) were presented on the card in red for 1 s if the trial was a hit, otherwise “--" (i.e., no-reward outcome) was presented on the card. The total amount of points earned within the block, which was displayed below the screen throughout the block, was updated only for hit trials. After the presentation of the outcome for 3 s, an inter-trial interval (ITI) was started, and a fixation cross was presented at the center of the screen for 2–4 s. In the forced-choice blocks, the stimulus presentation was the same as that in the free-choice blocks, except that a yellow frame was presented before the participant’s decision, and the participant was required to choose the framed card. The cards framed by the computer in yellow were determined based on the participants’ choices obtained in a pilot study. Under our task setting regarding the winning probabilities of the cards (see below), if participants made their choices completely at random (i.e., no learning), then the theoretical expected value of the proportion of reward trials would be 37.5%. On the other hand, even if participants selected a high-value card in as many as 80% of the trials (an unrealistic assumption given that participants had to explore at least the first few out of eight trials in each block), then the theoretical expected value of the proportion of reward trials would be 45%. The proportion of reward trials in the forced condition that we set (∼41.5%) fell in the middle of this range agreed well with the actual participants’ choices in the free-choice condition.

The free-choice and forced-choice blocks were alternated during each recording session (**Fig. 1B**). Winning probabilities of two cards were selected from three probability sets (25– 0%, 50–25%, 75–50%) in each block and were changed pseudo-randomly between blocks. The three probability sets comprised three levels: high, medium, and low. The combination of probabilities was designed so that learning would take some time in the free-choice conditions and would be equal with respect to the difference between low probability and high probability in each combination. The winning probability set was paired with the free- and forced-choice conditions (the same probability set as in the free-choice condition was used in the next forced-choice condition). To assess the degree to which the participants felt a sense of control over the completed blocks, we asked them to indicate how well they were able to draw the cards the way they wanted, using a five-point rating scale at the end of each block. The participants were required to answer this question by moving the cursor.

The stimulus presentation was controlled using PsychoPy (ver. 2020.1.1). The visual stimuli were projected onto a screen 160 cm in front of the participants, and the participants responded using an MRI/MEG-compatible 4-button box (Current Designs, Inc., Philadelphia, United States).

### Behavioral data analysis

#### Computational models

We used RL models to analyze the participants’ choice behavior under free-choice conditions. We consider the following eight models: RL1. This was a standard Q-learning model (*21, 62, 63*) in which the values of the two options (i.e., actions) at trial *t* (denoted as Q_A_(t) and Q_B_(t)) were updated based on outcome feedback. For example, if the participant chose option A, the value of the chosen option (Q_A_(t)) was updated according to the following equation:

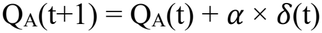

in which *α* represents the learning rate and *δ* represents the prediction error. The prediction error *δ* was defined as follows: *δ*(t) = R(t) – Q_A_(t), where R(t) denotes the reward outcome (50 or 0 points). The probability of choosing option A (P_A_(t)) was modeled using the following softmax function:

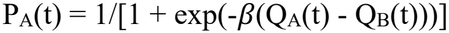

in which *β* represents inverse temperature. The values of the two options at the first trial of a block were set as the mean expected value of the two options (i.e., Q_A_(t) = Q_B_(t) = 50 × (P_1_ + P_2_)/2, where P_1_ and P_2_ were the winning probabilities of the two options), assuming that participants assigned the same value to both options at the beginning of a block.

RL2. This model was analogous to RL1, but also considered a decay of value for the unchosen option (Collins et al., 2017; Sugawara and Katahira, 2021; Suzuki et al., 2021). For instance, if the participant chose option A, the value of the option not chosen (Q_B_(t)) decays as follows:

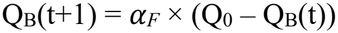

in which *α_F_* represents the forgetting rate and Q_0_ represents the value of each option at the first trial of a block (i.e., 50 × (P_1_ + P_2_)/2).

RL3. This model was analogous to RL1 but additionally considered choice perseverance (Sugawara and Katahira, 2021; Suzuki et al., 2021). If the participant chose option A in trial *t*, the choice trace was defined as follows:

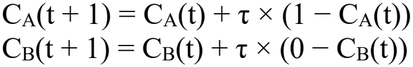

in which C_A_(t) and C_B_(t) represent the choice traces of the chosen and unchosen options (here, options A and B), respectively, and τ (0 ≤ τ ≤ 1) represents the decay rate. In addition, the choice probability P_A_(t) was modeled using the following equation:

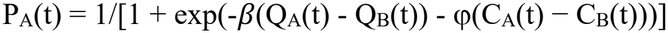

in which φ represents the degree to which the decision maker repeats the previous choice.

RL4. This model was analogous to RL1 but additionally considered both the decay of the value for the unchosen option and choice perseverance.

RL5-8. These models were equivalent to RL1-4, respectively, except that they assumed different learning rates for positive and negative prediction errors:

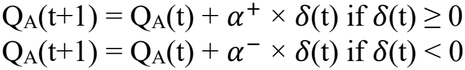

in which *α*^+^ and *α*^−^ represented learning rates for the positive and negative prediction errors, respectively.

We fit each participant’s choice data to these models using RStan (version 2.32.6). Trials in which the participants did not respond were excluded from model fitting. We set the initial prior distributions of *α*, *α_F_*, τ, φ, and *β* as Beta(2, 2), Beta(1, 1), Normal(0, 5), Beta(2, 2), and Gamma(2, 3), respectively (Sugawara and Katahira, 2021; Suzuki et al., 2021). We estimated the posterior distributions using the Markov Chain Monte Carlo (MCMC) algorithm with four chains of 5,000 (including 2,500 burn-in) samples each. We evaluated the goodness of fit of the models based on WAIC (*100, 101*). WAIC was computed using the *loo* package in R (*102*) for each participant and then summed across participants for each model. A lower WAIC value indicates a better fit of the model to the data. We found that RL8 provided the lowest WAIC value among the eight models (WAIC = 4209.37; Supplementary Fig. 1), indicating that RL8 offered the best fit. In addition, we computed the Akaike weight for each model (Burnham & Anderson, 2002; Trepka et al., 2021), as follows:

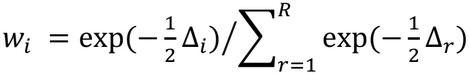

in which *w_i_* represents the Akaike weight of the *i*’th model, Δ*_i_* represents the WAIC difference (relative to the best-fit model) of the the *i*’th model, and *R* represents the model size. Akaike weights represent the relative likelihood of a model (among the candidate models), given the data. The trial-wise RL variables (e.g., Q value and prediction error) estimated from RL8 were used in the subsequent behavioral and MEG analyses. The trial-wise RL variables in the forced-choice condition were computed using the same model as the free choice condition.

### Linear mixed-effects model analysis of reaction times

We analyzed the reaction times in the free-choice condition using a linear mixed-effects model (implemented by *glme* function in MATLAB), with the following factors as independent variables: i) the absolute difference in the values of the two options in each trial and ii) a binary variable indicating the position of the chosen option (left or right). An additional categorical variable, indicating participant ID, was included as a random factor. The dependent variable (log-transformed reaction time) and independent variables were z-scores normalized before inclusion in the model.

### Linear mixed-effects model analysis of subjective ratings

We also analyzed the subjective ratings using a linear mixed-effects model with the following factors as independent variables: i) a categorical variable indicating the choice context (free *vs.* forced choice), ii) the chosen Q value at the last trial of each block, iii) the interaction term of i) and ii), and iv) the summed points obtained in each block. An additional categorical variable, indicating participant ID, was included as a random factor. The dependent (i.e., subjective ratings) and independent variables were z-scores normalized before inclusion in the model.

### MEG and MRI data acquisition

#### Magnetoencephalography (MEG)

The MEG data were recorded in the sitting position using a 306-channel MEG system (Elekta Neuromag TRIUX; MEGIN Oy, Croton Healthcare, Helsinki, Finland). The recordings were performed in a magnetically shielded room at the National Center of Neurology and Psychiatry. The MEG signals were sampled at 1,000 Hz and bandpass-filtered online between 0.1 and 330 Hz. Five head-position indicator (HPI) coils were used to continuously track the participants’ head motions. The positions of the HPI coils relative to the participant’s head were measured using a three-dimensional digitizer (Polhemus Isotrack) prior to MEG measurement. Vertical electrooculogram (EOG) and electrocardiogram (ECG) were recorded to detect eye blinks and heartbeats, respectively.

### Magnetic resonance imaging (MRI)

MRI data were acquired using a 3T MRI scanner equipped with a 32-channel head coil (Siemens Skyra). An anatomical T1-weighted image was obtained for each participant using a magnetization prepared rapid gradient echo (MPRAGE) sequence (repetition time: 2500 ms, echo time = 2.18 ms, flip angle = 8°, resolution = 0.8 mm × 0.8 mm × 0.8 mm). An anatomical T2-weighted image, neuromelanin MRI, diffusion MRI, and resting-state fMRI data were also obtained but are not discussed in this report.

### MEG data analyses

#### MEG data preprocessing

After denoising with Sig3-Denoise (*103*), we performed signal space separation and movement correction were performed using MaxFilter (*99*). Subsequently, the MEG data were preprocessed using the Oxford Center for Human Brain Activity (OHBA) Software Library (OSL) run on MATLAB R2024a. MEG data were first coregistered with the participant-specific T1-weighted structural MRI using the RHINO algorithm, high-pass filtered at 0.5 Hz, and downsampled to 200 Hz. Artifact rejection was performed using the AFRICA algorithm, whereby the independent components correlated with the ECG and/or EOG (*r* > 0.5) were removed. Bad segments were marked by first dividing the continuous MEG time series into 1-s nonoverlapping windows and then detecting the windows with outliers, which were identified based on the generalized extreme Studentized deviate method (*104*) implemented in OSL. The preprocessed MEG data were epoched with respect to the feedback period (−1 to +2 s relative to the onset of feedback).

### Source reconstruction

To reconstruct the MEG signals in the source space, we followed the methods previously reported (*50, 51*). First, we normalized the MEG data across sensor types (i.e., magnetometers and gradiometers) using an eigenvalue decomposition algorithm (*105*). Next, we constructed a single-shell forward model and applied a beamforming algorithm (SPM, the bilateral beamformer (*105*)) with covariance computed within a 1–45 Hz frequency band to project the sensor data to the source space. We used a 5-mm grid in the MNI space.

#### HMM

We performed the HMM analysis following previous studies that applied the HMM to MEG data (*50–52, 61, 106*). As a first step, we parcellated the source-reconstructed MEG data to obtain a parcel-wise MEG time series. We employed weighted (non-binary) parcellation with 39 brain regions, which has been frequently used in previous MEG research and encompasses all subcortical areas (*50, 66, 107*). The time series for each parcel was extracted as the first principal component across the time series of the voxels included in the parcel. To mitigate spatial leakage of the source-space MEG signals (i.e., correlations of time series between neighboring regions), we applied the symmetric multivariate leakage correction method (*108*). Next, we computed the amplitude envelope (1–45 Hz) of the parcel-wise MEG time series using the Hilbert transform. The envelopes were smoothed with a 50-ms (i.e., 10 time points) moving average filter and z-score normalized for each parcel. The periods marked as bad segments were discarded, and the remaining continuous “good segments” were concatenated (with information about discontinuities in the time series considered in the following HMM estimation step). The resulting time series were further concatenated across participants and sessions and submitted for HMM inference (i.e., HMM inference was performed at the group level). We estimated the HMM using the HMM-MAR toolbox (*50*). We used the variational Bayes inference implemented in the HMM-MAR toolbox, adopting the stochastic inference option with the same parameters used by Quinn et al. (*50*) (maximum number of cycles = 500, tolerance = 10^-7^, forget rate = 0.7). The model inferred the state time series (*T* × *K*, where *T* is the total number of time points included in the HMM analysis and *K* is the number of state), *M* × 1 vector *μ_k_* indicating parcel-wise means (where *M* is the number of parcels) and *M* × *M* covariance matrix Σ*_k_* representing the statistical dependence (“functional connectivity”) of envelope time series between parcel pairs for each state. The model assumed that *μ_k_* and Σ*_k_* follow a multivariate normal distribution. We visualized *μ_k_* as a spatial map (for each state) indicating the parcel-wise means of the amplitude envelopes, and we also visualized power correlation between parcel pairs. We repeated the HMM inference ten times and determined the estimation result that gave the lowest free energy for a given number of states (*50*). To ensure robustness, we varied the number of states (*K* = 4, 5, and 6) and reported the results for *K* = 4 in the main text. We confirmed that our findings regarding the HMM analysis were robust to the selection of the number of states (i.e., similar patterns of states were observed with other *K*).

The relations between HMM-derived state time series and the task conditions were examined using a GLM framework (*50*). First, the estimated state time series (denoted as Gamma in HMM-MAR toolbox) was epoched with respect to a period starting from −1 s relative to the participant’s response and ending at +2 s relative to the onset of feedback (a 4.9-s period including the 1.9-s interval between the response and the onset of feedback). This definition was used because we focused on whole-brain dynamics between action selection and outcome feedback. We set the baseline period as −200 to −100 ms relative to the response onset. We applied GLMs to the epoched state time series of each participant, state, and time point. To quantify the simple effect of the task (regardless of the block-wise or trial-wise variables) on the HMM state time series, we used a design matrix that included a single, constant regressor (i.e., 1 for all trials). To quantify the effect of the choice context (i.e., free *vs.* forced choice), we used a design matrix that included the following two regressors: i) a binary regressor indicating the free-choice trials (1: free choice, 0: forced choice), and ii) a binary regressor indicating the forced-choice trials (1: forced choice, 0: free choice). The resulting beta coefficients were used to form the contrast-of-parameter-estimates (COPE) time series (e.g., free- *vs.* forced-choice trials, indicating whether a given state is preferentially associated with one condition over another). These COPE time series derived from GLM on state time series (i.e., Gamma) were referred to as task-evoked occupancies (*50*). Group-level statistical tests were performed, using nonparametric permutation tests implemented in the HMM-MAR toolbox (one-sample t test with 1,000 permutations, corrected for time points and states). Specifically, in each iteration of the permutation, the data from a random subset of the participants were sign-flipped, and the group-level task-evoked occupancy was then computed. The null distribution was created by gathering the maximal values of this group-level task-evoked occupancy (across time points and states) over the 1,000 permutations. The *P* values were obtained by comparing the actual (i.e., observed) maximal values of the group-level task-evoked occupancy with the null distribution (*50*). Additionally, we computed the *K* × *K* transition probability matrix from the estimated HMM results. Specifically, the transition probability matrix was first computed for each participant and condition (using the time points between 0 and 500 ms after the onset of feedback), then averaged across participants. For the statistical test comparing the free- and forced-choice conditions, we created null distributions by flipping the condition labels in a random subset of participants and calculated the absolute difference in the group-averaged transition probabilities between the two (dummy) conditions 1,000 times. We derived the *P* values by comparing this null distribution with the actual absolute difference in the transition probabilities between the two conditions.

To clarify the results obtained by this analysis, we performed the following additional analyses. First, we performed the same analysis by focusing on the cue and option periods. In this analysis, we epoched the HMM-derived state time series with respect to a period starting from −1 s relative to the cue onset and ending at +1 s relative to the option onset (a 3.0-s period including the 1.0-s cue presentation period). We set the baseline period as −200 to −100 ms relative to the cue onset. All other settings were identical to the main analysis regarding the epoch spanning from the participant’s response to the onset of feedback. Second, to exclude the possibility that the observed effect of the choice context on the HMM state time series was merely due to difference in reaction time between the free- and forced-choice trials, we ran another GLM in which we additionally included the trial-wise reaction times as a regressor of no interest. Third, to investigate the frequency specificity of the effects of the choice context, we repeated the HMM analysis using the amplitude envelopes of the parcel-wise MEG time series with the following four frequency bands: delta (1–4 Hz), theta (4–8 Hz), alpha (8–13 Hz), and beta (15–35 Hz).

To investigate the link between individual learning rates and HMM state dynamics, we computed across-participant Spearman correlations between the learning rates (α⁺, α⁻, and their difference, α⁺ − α⁻) and the participant- and state-specific task occupancies (the free-choice minus forced-choice contrast) averaged within the pre-feedback period (0–500 ms before the onset of feedback) and feedback period (0–500 ms after the onset of feedback).

### Source-space MEG signal analysis

The event-related MEG time series analysis was performed on the source space. We focused on the feedback period (i.e., −1 s to +1.5 s relative to the onset of feedback) because we were interested in how MEG responses were modulated by feedback information (e.g., prediction error) on a trial-by-trial basis. We used a GLM to estimate the effects of trial-wise variables on the source-reconstructed MEG signals at each voxel and time point. We applied 50-ms (i.e., 10 time points) moving average filter to the MEG time series prior to the GLM estimation, and set the baseline period as −200 to −100 ms relative to the onset of feedback. In this GLM, we treated positive and negative prediction errors as separate variables. The positive prediction error at trial *t* (pPE(t)) was defined as: pPE(t) = sPE(t) if sPE(t) ≥ 0; pPE(t) = 0 if sPE(t) < 0, where sPE(t) represented the signed prediction error. Likewise, the negative prediction error at trial *t* (nPE(t)) was defined as: nPE(t) = |sPE(t)| if sPE(t) ≤ 0; nPE(t) = 0 if sPE(t) > 0. We included the following six regressors: i) a binary regressor indicating the free-choice trials (1: free choice, 0: forced choice), ii) a parametric regressor denoting the trial-wise positive prediction error (pPE(t)) in the free-choice trials, iii) a parametric regressor denoting the trial-wise negative prediction error (nPE(t)) in the free-choice trials, iv) a binary regressor indicating the forced-choice trials (1: forced choice, 0: free choice), v) a parametric regressor denoting pPE(t) in the forced-choice trials, vi) a parametric regressor denoting nPE(t) in the forced-choice trials. To control for the effect of trial-wise reaction time, we ran another GLM including the trial-wise reaction times as an additional regressor. Furthermore, we performed a supplementary GLM analysis in which we modeled the effect of reward *vs.* no-reward outcomes (i.e., categorical) instead of reward prediction errors (i.e., parametric effects). Specifically, we included the following four regressors: (i) a binary regressor indicating the free-choice trials (1: free choice, 0: forced choice), (ii) a binary regressor denoting the feedback type (1: reward outcome, 0: no-reward outcome) in the free-choice trials, (iii) a binary regressor indicating the forced-choice trials (1: forced choice, 0: free choice), and (iv) a binary regressor denoting the feedback type (1: reward outcome, 0: no-reward outcome) in the forced-choice trials.

GLMs were estimated at each run, using the trials in which the participant made a response, with bad segments (defined during preprocessing) excluded. The beta coefficients estimated for individual regressors were combined in a linear manner to form COPEs, which were averaged across sessions and then submitted for group-level analysis. Statistical tests were performed on participant-wise COPEs averaged within each of eight 50-ms nonoverlapping time bins spanning from 100 to 500 ms after the onset of feedback, which was of primary interest. For whole-brain analyses, we reported stringent voxelwise FWE-corrected (across the whole brain) *P* values based on permutation tests using the *randomise* function of FSL (non-parametric one-sample t test *vs.* 0, with 5,000 permutations). Peak activations and cluster sizes for each contrast and time bin were derived from the *cluster* tool of FSL by applying a threshold of voxelwise FWE-corrected *P* < 0.001 (to minimize the risk of false positives). We did not use four-dimensional (4D) cluster-based permutation tests, because we were interested in which specific brain regions responded at a given time period (*109*). Our particular focus on a time period in the feedback phase was partially leveraged by the results of HMM analysis (i.e., the transient change in task-evoked occupancies 250–300 ms after the onset of feedback), meaning that the selection of the time period and the subsequent spatial (whole-brain) analysis are not completely independent. Thus, the resulting *P* values should be interpreted with caution. It is noteworthy, however, that our primary interest in the 250–300 ms period after the onset of feedback was consistent with previous studies relating to the processing of feedback (*110, 111*). The COPE time series were plotted from −0.5 to +1.5 s relative to the onset of feedback for visualization.

### Region-of-interest (ROI) analysis

To supplement the whole-brain GLM described above, we performed ROI analyses focusing on regions previously implicated in processing prediction error (*32*). Based on previous studies, we used the Automated Anatomical Labeling (AAL) to define the anterior striatum (bilateral caudate and putamen, y ≥ 0) (*112*), anterior insula (bilateral insula, y ≥ 0) (*113, 114*), anterior and posterior hippocampus (bilateral hippocampus, separated by y ≥ -21 and y < -21) (*115, 116*). Although earlier work on the hippocampal roles in reward processing highlighted the role of the anterior part of the hippocampus (with its strong anatomical connection to the reward system, e.g., the nucleus accumbens), more recent work suggests that the posterior part of the hippocampus may also be involved (*116, 117*). We thus included both the anterior and posterior hippocampus. For the pre-SMA, precuneus, ventromedial prefrontal cortex, and inferior parietal lobule, we defined the ROIs as the clusters reported in a recent meta-analysis on prediction error (*32*) (thresholded meta-analysis map of “Typical PE”), because the AAL was not suitable to define these regions (e.g., too large or ill-split by anatomical borders). We extracted whole-brain GLM results (described above) from the voxels included in each ROI (**Supplementary Fig. 11**) and averaged them across voxels within the ROI. Statistical tests were performed using cluster-based permutation tests (*118*) implemented in OSL (nonparametric one-sample t test with 5,000 permutations, corrected for time points). Of note, the ROI-wise GLM analysis was performed to illustrate possible differential response patterns among the prediction error-related regions beyond the cluster identified in the whole-brain analysis (i.e., the dorsal striatum). Thus, the ROI analysis was used primarily for qualitative descriptions rather than statistical inferences.

### Time-frequency analysis

To clarify the spectral characteristics of the MEG responses to prediction error, we performed time-frequency analysis in the regions identified in the whole-brain GLM analysis. We extracted the MEG time series from corresponding ROIs (i.e., inferior parietal lobule, anterior hippocampus and anterior striatum) as the first principal component derived from PCA. We performed a wavelet analysis (with a morlet factor of 6) between 1 and 45 Hz with 2-Hz frequency bins. We set the time window of the GLM analysis as −0.5 to +1.5 s with respect to the onset of feedback (which was shorter than the epoch to avoid the edge effect). We employed a GLM analysis in a similar manner as the source-space MEG signal analysis. We included the following six regressors: i) a binary regressor indicating the free-choice trials (1: free choice, 0: forced choice), ii) a parametric regressor denoting the trial-wise positive prediction error (pPE(t)) in the free-choice trials, iii) a parametric regressor denoting the trial-wise negative prediction error (nPE(t)) in the free-choice trials, iv) a binary regressor indicating the forced-choice trials (1: forced choice, 0: free choice), v) a parametric regressor denoting pPE(t) in the forced-choice trials, and vi) a parametric regressor denoting nPE(t) in the forced-choice trials. Statistical tests were performed using two-dimensional (2D) cluster-based permutation tests implemented in OSL (cluster-defining alpha = 0.01, non-parametric one-sample t test with 5,000 permutations, corrected for time points and frequency bins) during the time period of 0 to +1.5 s after the onset of feedback.

To clarify the spectral characteristics of the MEG responses to chosen action values, we performed time-frequency analysis in the region of the pre-SMA. We extracted the MEG time series from the corresponding ROI (i.e., pre-SMA) as the first principal component derived from PCA. We performed a wavelet analysis (with a morlet factor of 6) between 1 and 45 Hz with 2-Hz frequency bins. We set the time window of the GLM analysis as −1.5 to +2.0 s with respect to the response onset. In this GLM, we included the following four regressors: i) a binary regressor indicating the free-choice trials (1: free choice, 0: forced choice), ii) a parametric regressor denoting the trial-wise chosen action value in the free-choice trials, iii) a binary regressor indicating the forced-choice trials (1: forced choice, 0: free choice), and iv) a parametric regressor denoting the trial-wise chosen action value in the forced-choice trials. To control for the effect of trial-wise reaction time, we ran another GLM while including trial-wise reaction times as an additional regressor. Statistical tests were performed using 2D cluster-based permutation tests implemented in OSL (cluster-defining alpha = 0.01, non-parametric one-sample t test with 5,000 permutations, corrected for time points and frequency bins) during the time period of −1.5 to 0 s before the onset of response.

## Data and materials availability

Data are available upon request from Madoka Matsumoto.

## Acknowledgments

We thank K. Matsumori, A. Gunji, T. Sumiyoshi, H. Takahashi, Y. Kaneko, and K. Nakagome for helpful discussions.

## Funding

This study was supported by JST [Moonshot R&D][Grant Number JPMJMS2294], MEXT Grant-in-Aid for Scientific Research on Innovative Areas [Grant Number JP21H00222] awarded to M. Matsumoto, and JSPS [KAKENHI] [Grant Number JP17H05929] awarded to K. Iijima.

## Contributions

M.M., K.I., K.M., T.H., and R.A. designed the study; M.M., K.I., and M.A. performed the research; M.M., H.T., and R.A. analyzed the data; M.M., K.M., T.H. , and R.A. wrote the manuscript; and M.M. supervised the study.

## Competing interests

The authors declare no competing interests.

## Supplementary Information

**Supplementary Figure 1.**
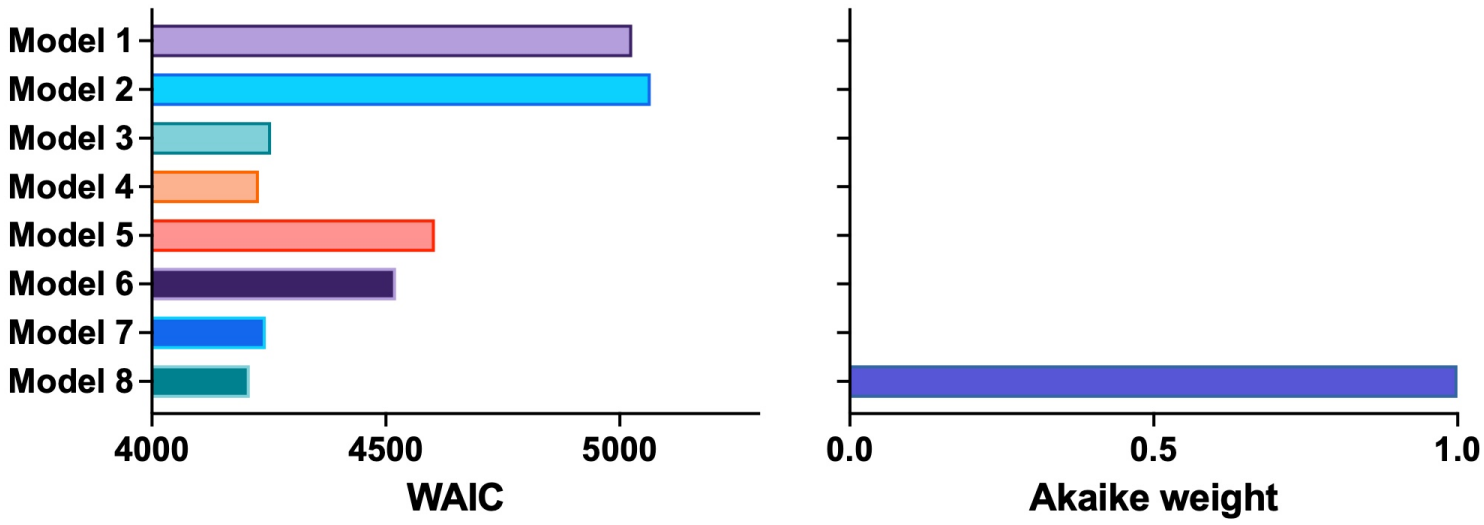
Comparison of goodness-of-fit of eight Q-learning models, varying as to whether they assumed i) a symmetrical update of the Q value or an asymmetrical update between the positive and negative prediction errors, ii) forgetting of the Q value for the unchosen action, and iii) choice perseveration (see Methods). Bar graphs indicate the widely applicable information criterion (WAIC) and Akaike weights based on the WAIC

**Supplementary Figure 2.**
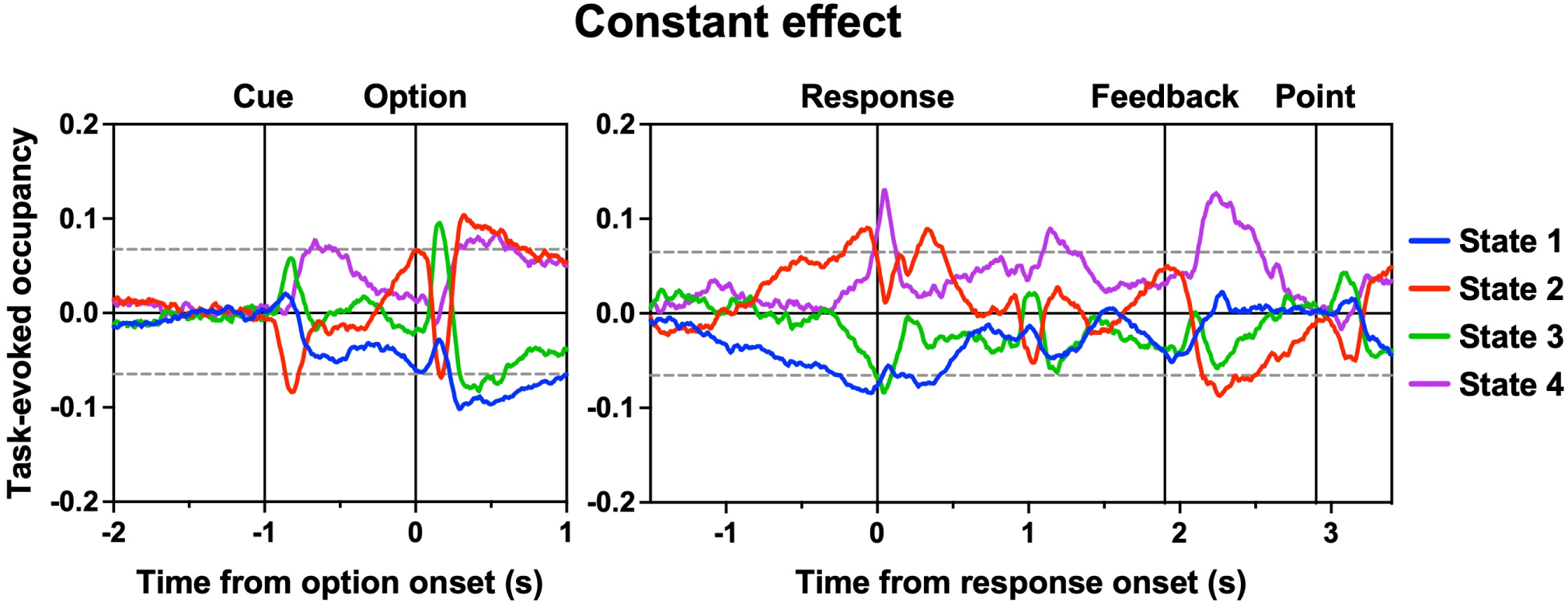
Time-course of task-evoked occupancy in each brain state from the action selection to outcome feedback in the constant effect. Thin dotted horizontal lines indicate threshold values corresponding to *P* = 0.05 (cluster-based permutation test)

**Supplementary Figure 3.**
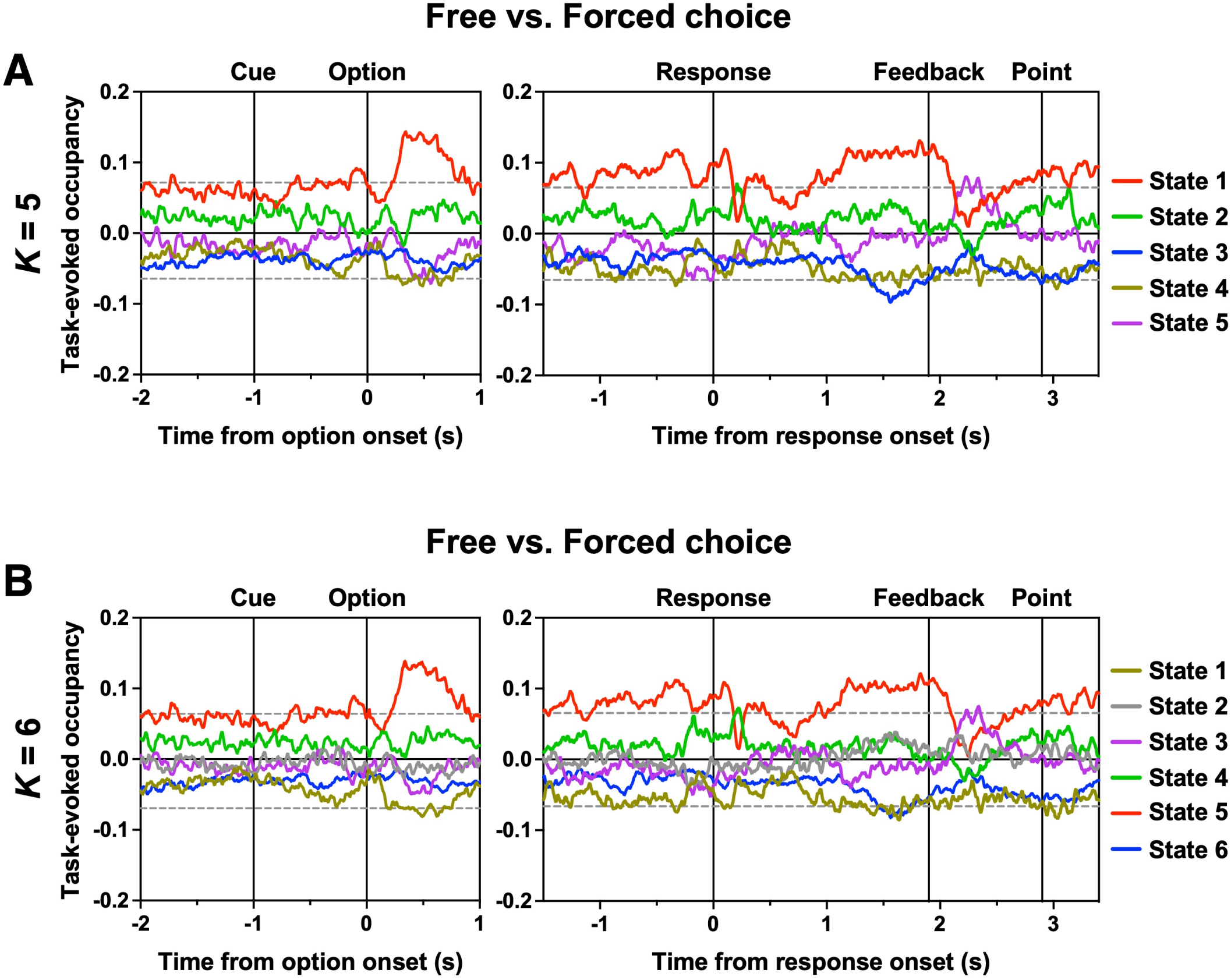
Time course of task-evoked occupancy in each state from the action execution to the feedback contrasting the free-and forced-choice conditions (free > forced) in *K* = 5 **(A)** and *K=* 6 **(B).** Thin dotted horizontal lines indicate threshold values corresponding to *P* = 0.05 (cluster-based permutation test).

**Supplementary Figure 4.**
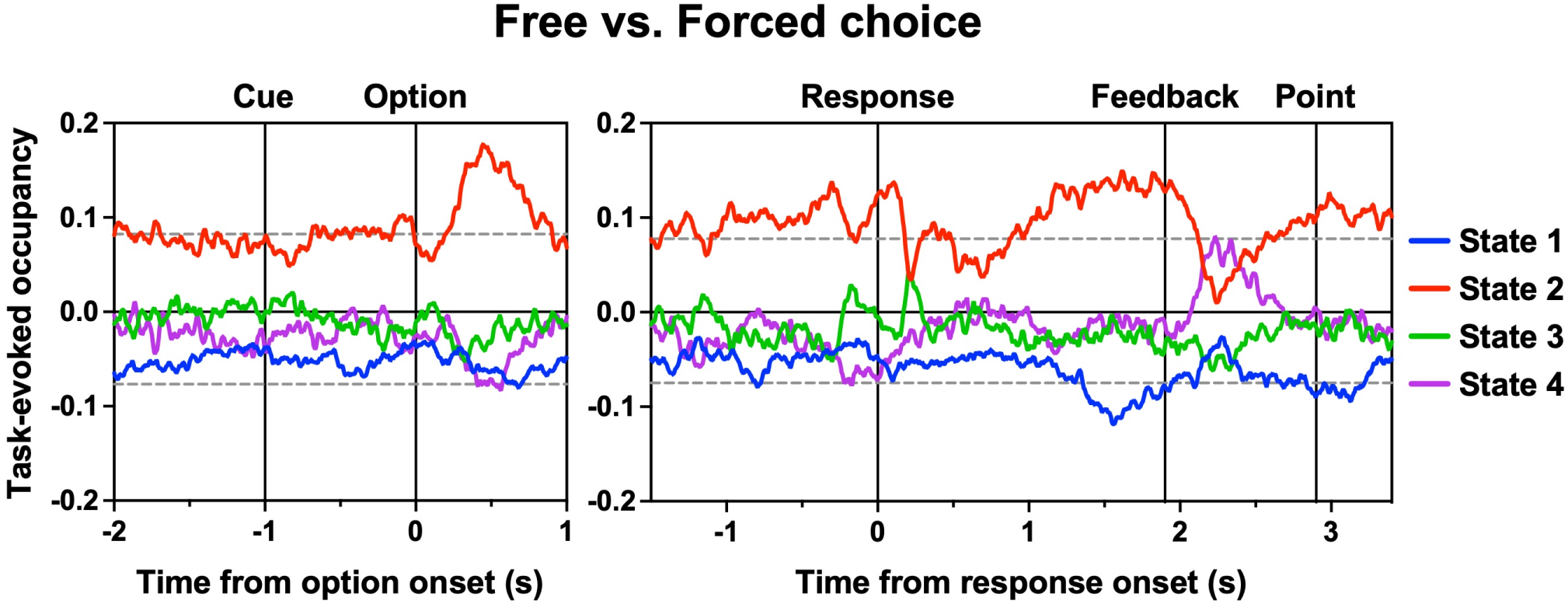
Time course of task-evoked occupancy in each state from the action execution to the feedback contrasting the free- and forced-choice conditions (free > forced), when the effect of reaction times are regressed out. Thin dotted horizontal lines indicate threshold values corresponding to *P* = 0.05 (cluster-based permutation test)

**Supplementary Figure 5.**
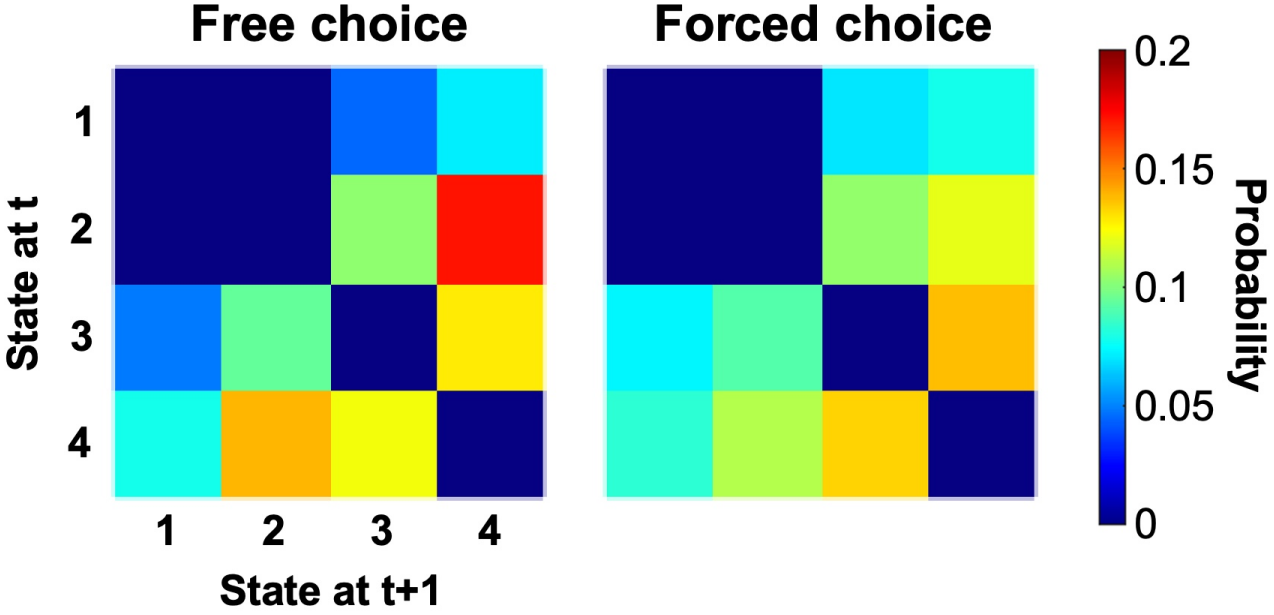
Transition probabilities of the states during the feedback period in the free- and forced-choice conditions

**Supplementary Figure 6.**
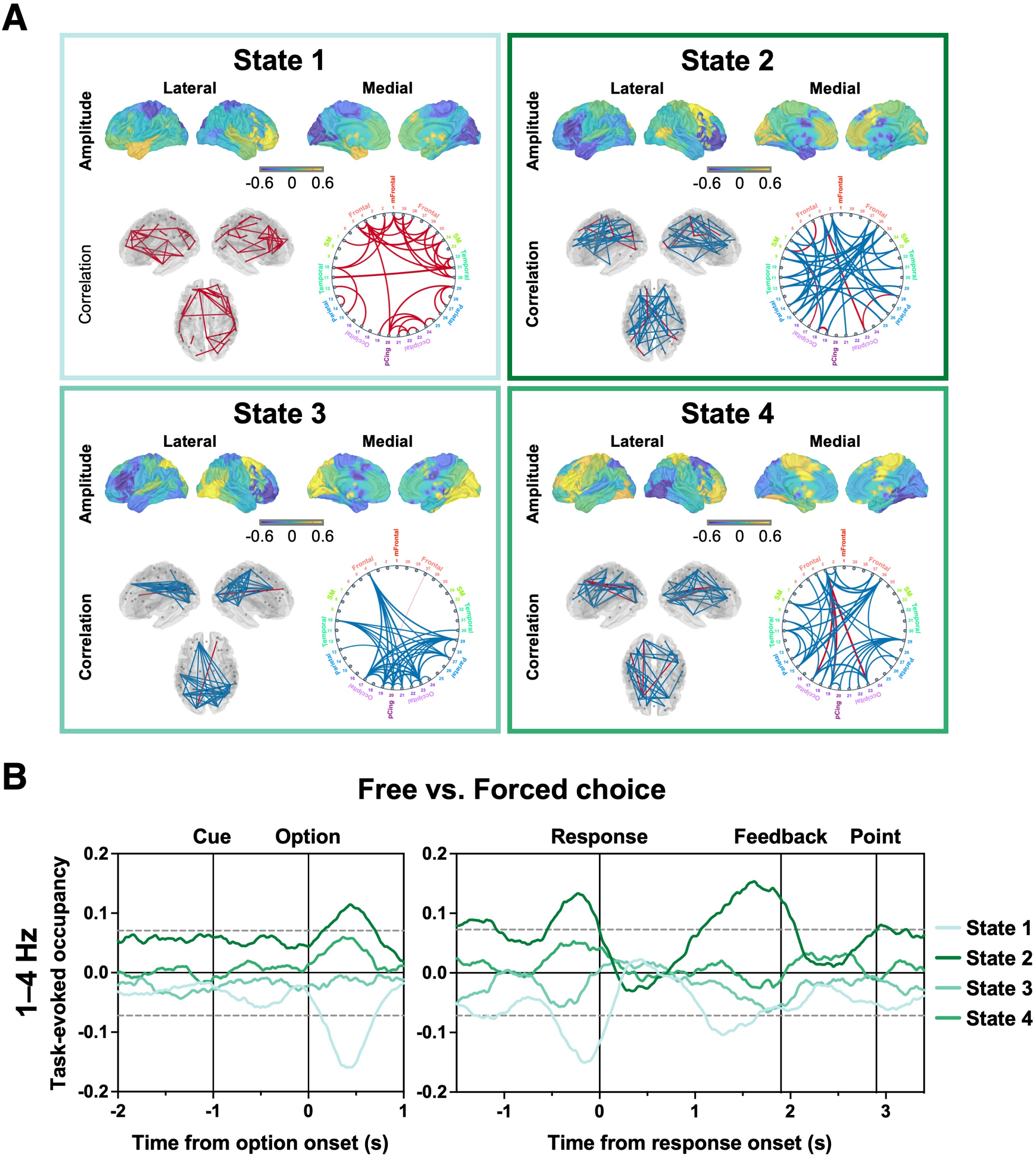
Whole-brain dynamics results. (A) Brain states identified using Hidden Markov Modeling Wideband (1-4 Hz). Power amplitude maps and correlation maps between brain parcels are displayed for the four states. The correlation networks only show high-valued connections (top 5%). In the circular plots, each numbered dot represents one brain parcel. mFrontal: medial frontal, pCingulate: posterior cingulate, SM: sensorimotor cortex **(B)** Time-course of task-evoked occupancy in each brain state from the action selection to outcome feedback contrasting the free- and forced-choice conditions (free > forced). Thin dotted horizontal lines indicate threshold values corresponding to *P* = 0.05 (cluster-based permutation test).

**Supplementary Figure 7.**
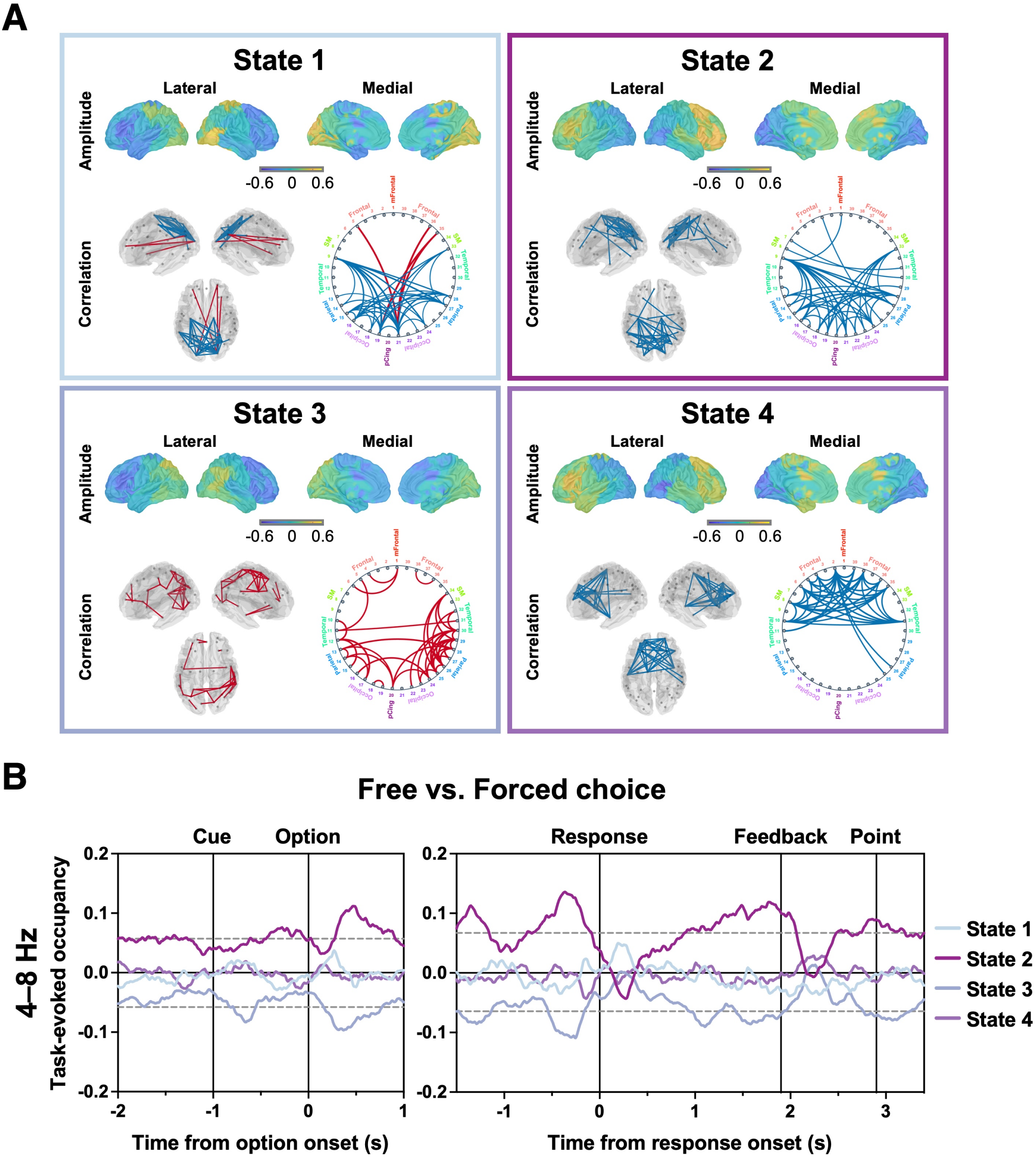
Whole-brain dynamics results. (A) Brain states identified using Hidden Markov Modeling Wideband (4-8 Hz). Power amplitude maps and correlation maps between brain parcels are displayed for the four states. The correlation networks only show high-valued connections (top 5%). In the circular plots, each numbered dot represents one brain parcel. mFrontal: medial frontal, pCingulate: posterior cingulate, SM: sensorimotor cortex **(B)** Time-course of task-evoked occupancy in each brain state from the action selection to outcome feedback contrasting the free- and forced-choice conditions (free > forced). Thin dotted horizontal lines indicate threshold values corresponding to *P* = 0.05 (cluster-based permutation test).

**Supplementary Figure 8.**
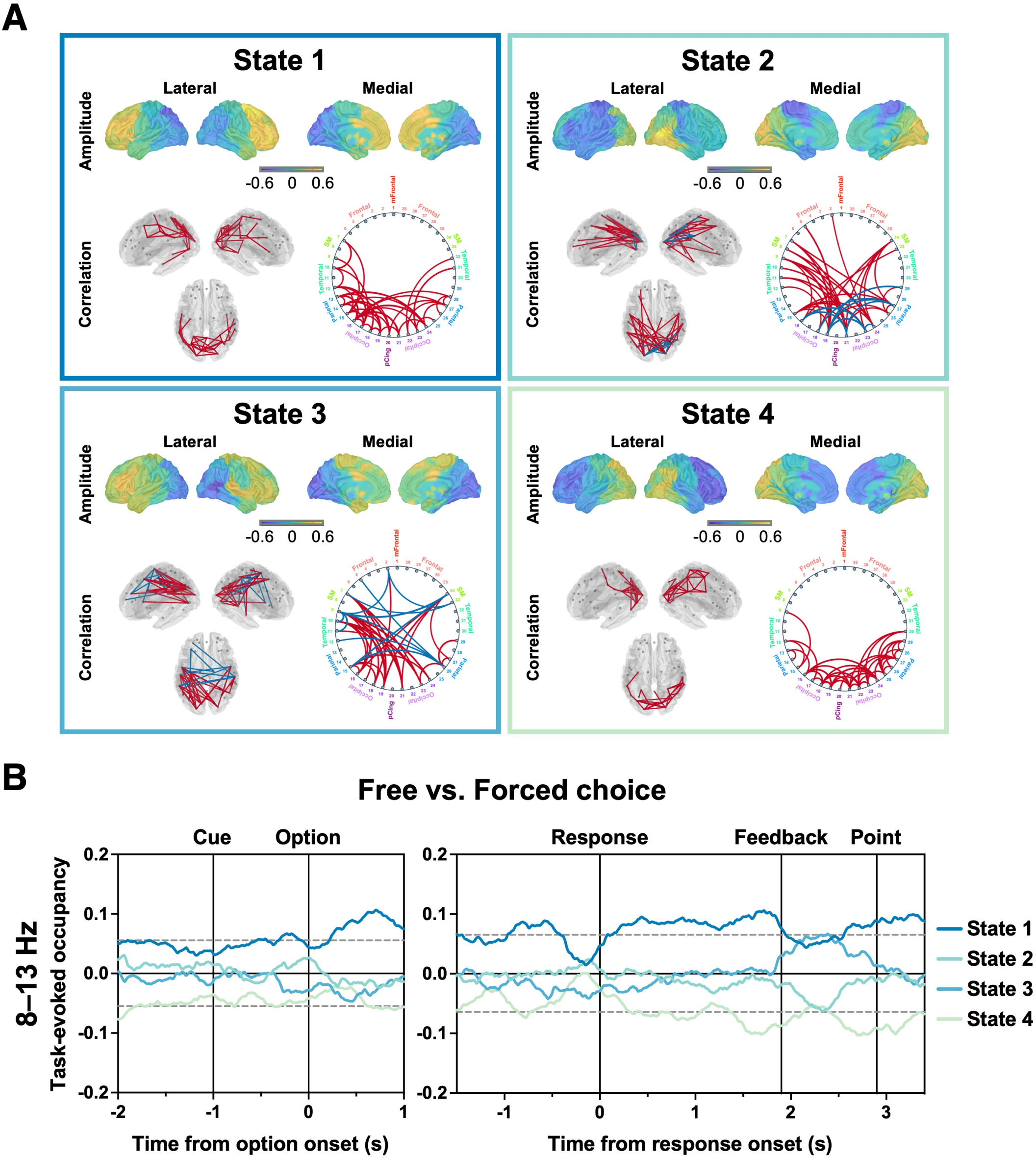
Whole-brain dynamics results. (A) Brain states identified using Hidden Markov Modeling Wideband (8-13 Hz). Power amplitude maps and correlation maps between brain parcels are displayed for the four states. The correlation networks only show high-valued connections (top 5%). In the circular plots, each numbered dot represents one brain parcel. mFrontal: medial frontal, pCingulate: posterior cingulate, SM: sensorimotor cortex **(B)** Time-course of task-evoked occupancy in each brain state from the action selection to outcome feedback contrasting the free- and forced-choice conditions (free > forced). Thin dotted horizontal lines indicate threshold values corresponding to *P* = 0.05 (cluster-based permutation test).

**Supplementary Figure 9.**
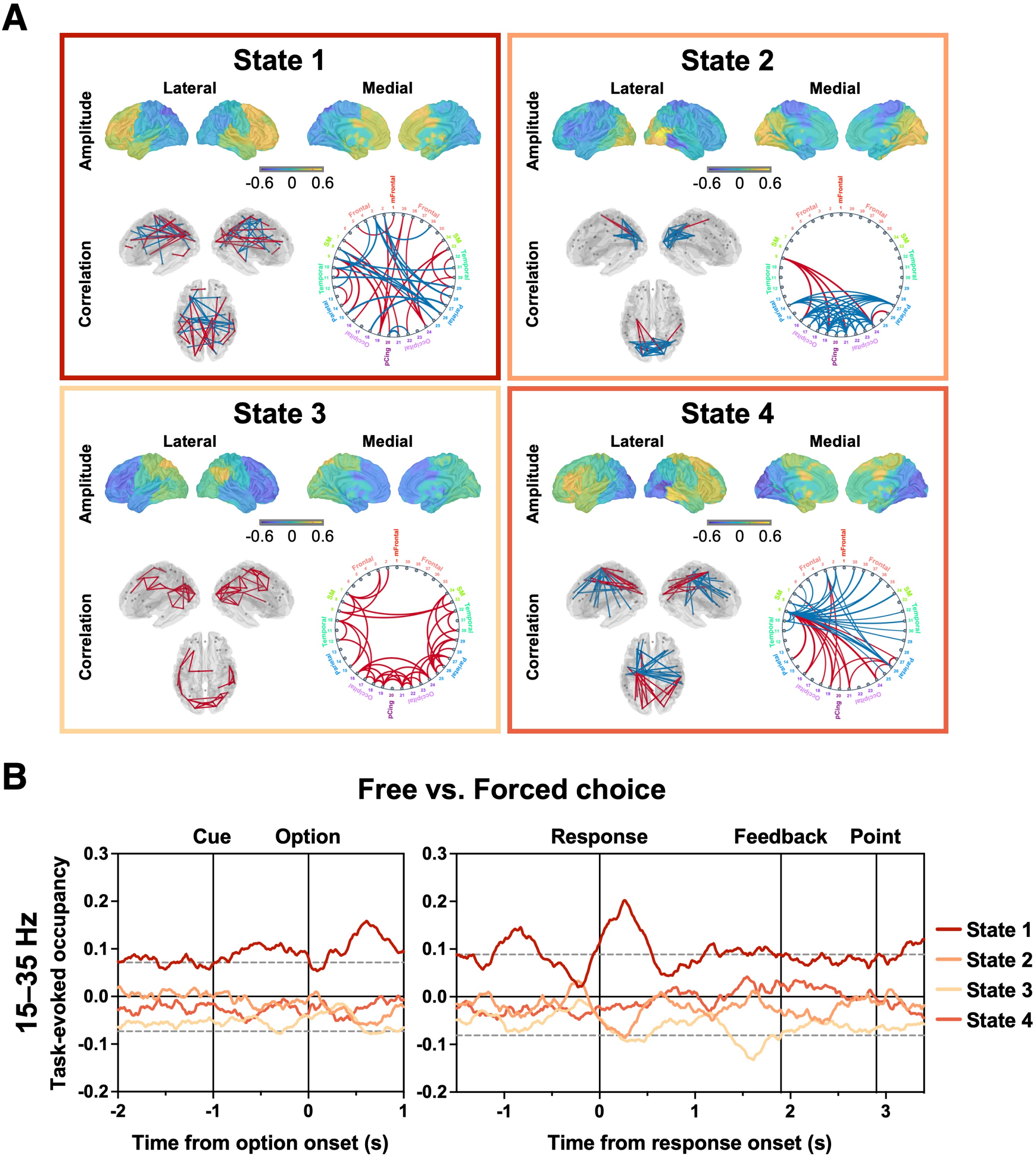
Whole-brain dynamics results. (A) Brain states identified using Hidden Markov Modeling Wideband (15-35 Hz). Power amplitude maps and correlation maps between brain parcels are displayed for the four states. The correlation networks only show high-valued connections (top 5%). In the circular plots, each numbered dot represents one brain parcel. mFrontal: medial frontal, pCingulate: posterior cingulate, SM: sensorimotor cortex (B) Time-course of task-evoked occupancy in each brain state from the action selection to outcome feedback contrasting the free- and forced-choice conditions (free > forced). Thin dotted horizontal lines indicate threshold values corresponding to *P* = 0.05 (cluster-based permutation test)

**Supplementary Figure 10.**
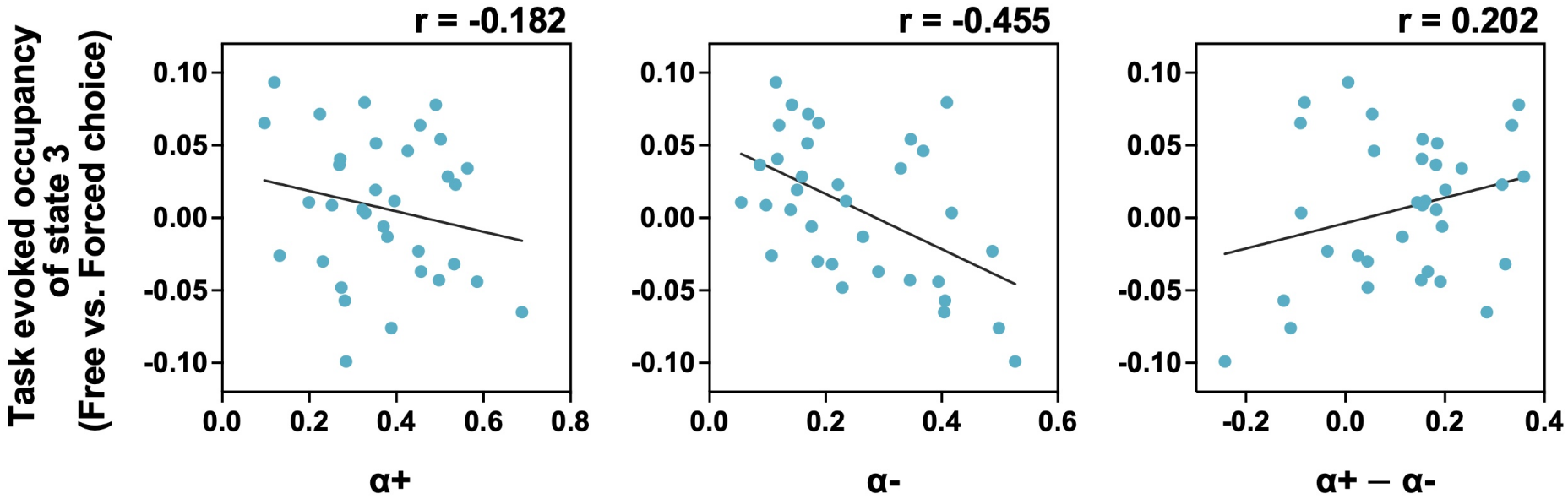
Scatterplots of correlation coefficients between learning rates (a) and task-evoked occupancy contrast (free vs. forced) during the pre-feedback period calculated for state 3 in the 8-13 Hz MEG signals

**Supplementary Figure 11.**
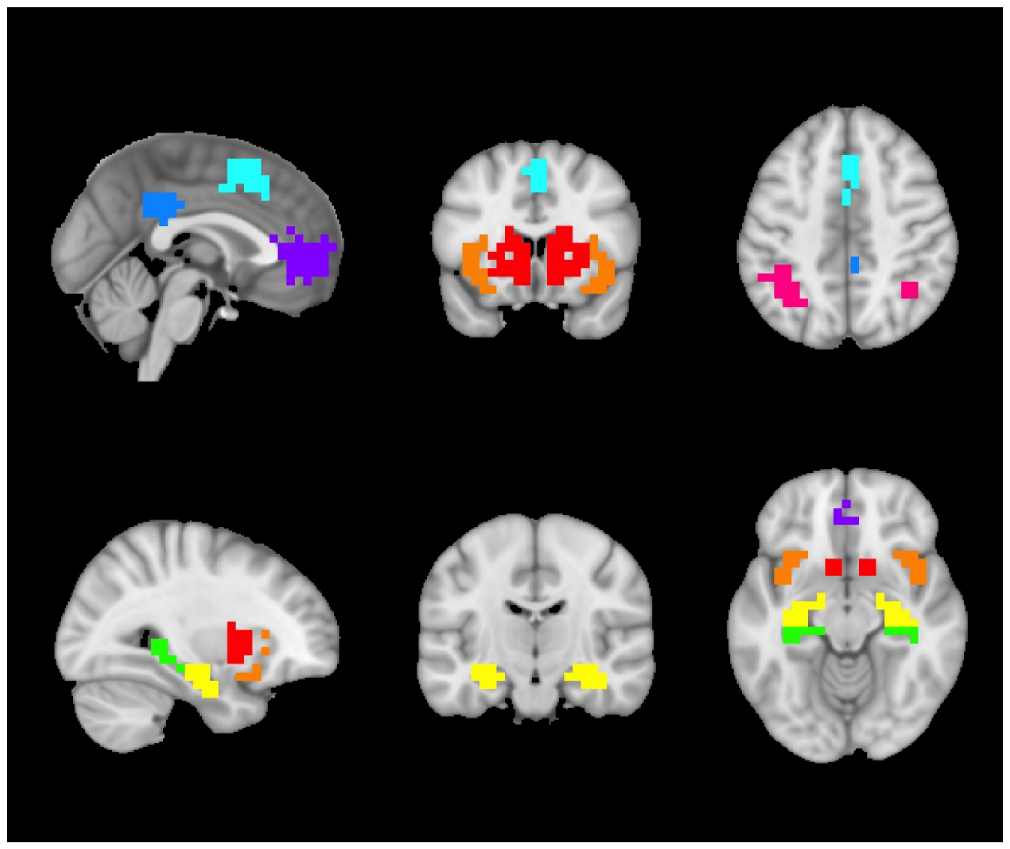
Defined ROIs. pink: inferior parietal lobule, yellow: anterior hippocampus, green: posterior HC, red: anterior striatum, orange: anterior insula, light blue: pre-supplementary motor area, purple: ventromedial prefrontal cortex, blue: precuneus

**Supplementary Figure 12.**
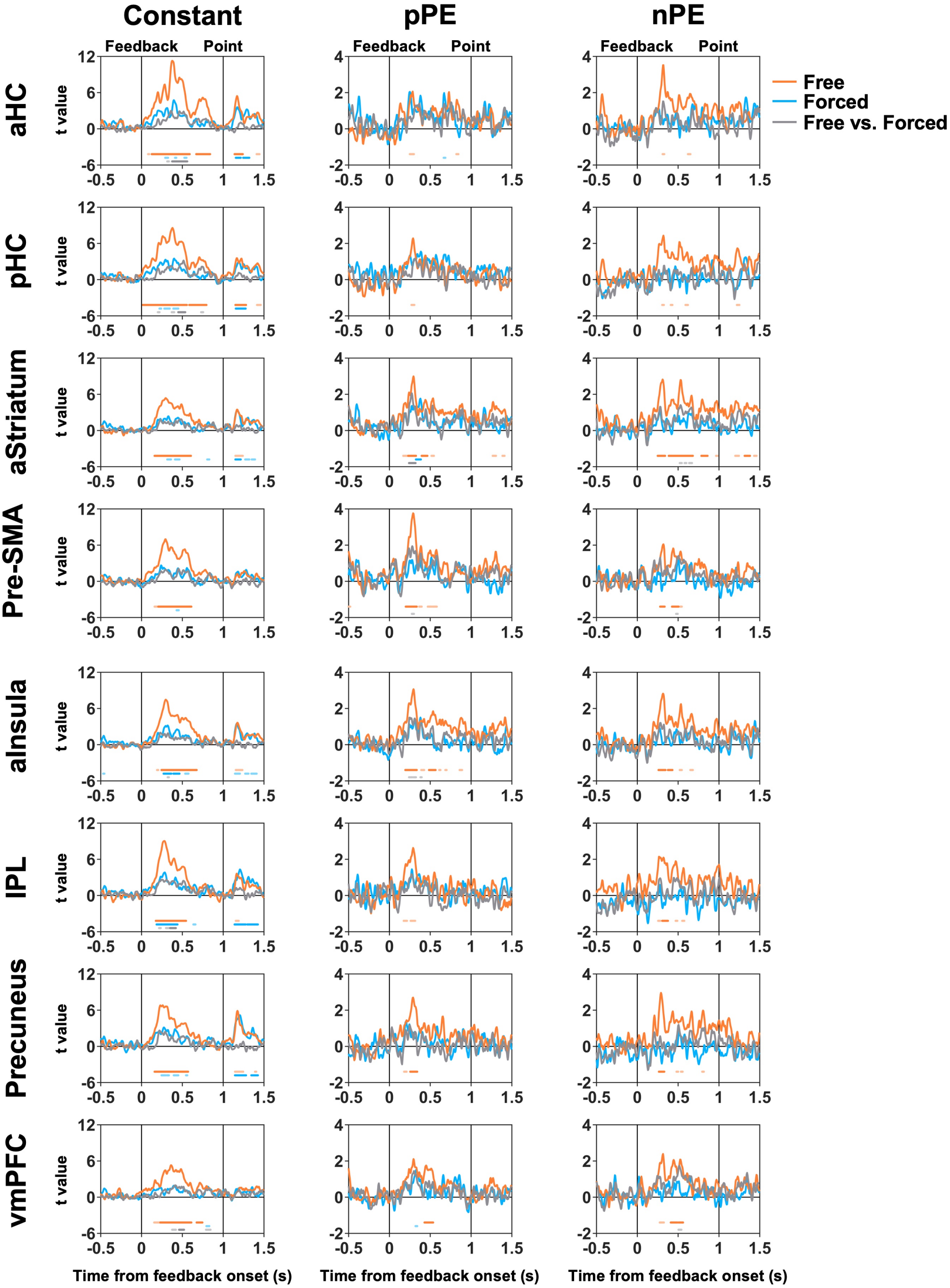
Time-course of t value calculated with the source level GLM in each ROI between free- vs. forced-choice conditions during the feedback period. The colored horizontal lines at the bottom of each plot depict time points with *P <* 0.05 (light colors) and *P <* 0.001 (dark colors) derived from cluster-based permutation tests. pPE: positive prediction error (PE), nPE: negative PE, IPL: inferior parietal lobule, aHC: anterior hippocampus, pHC: posterior HC, aStriatum: anterior striatum, aInsula: anterior insula, pre-SMA: pre-supplementary motor area, vmPFC: ventromedial prefrontal cortex

**Supplementary Figure 13.**
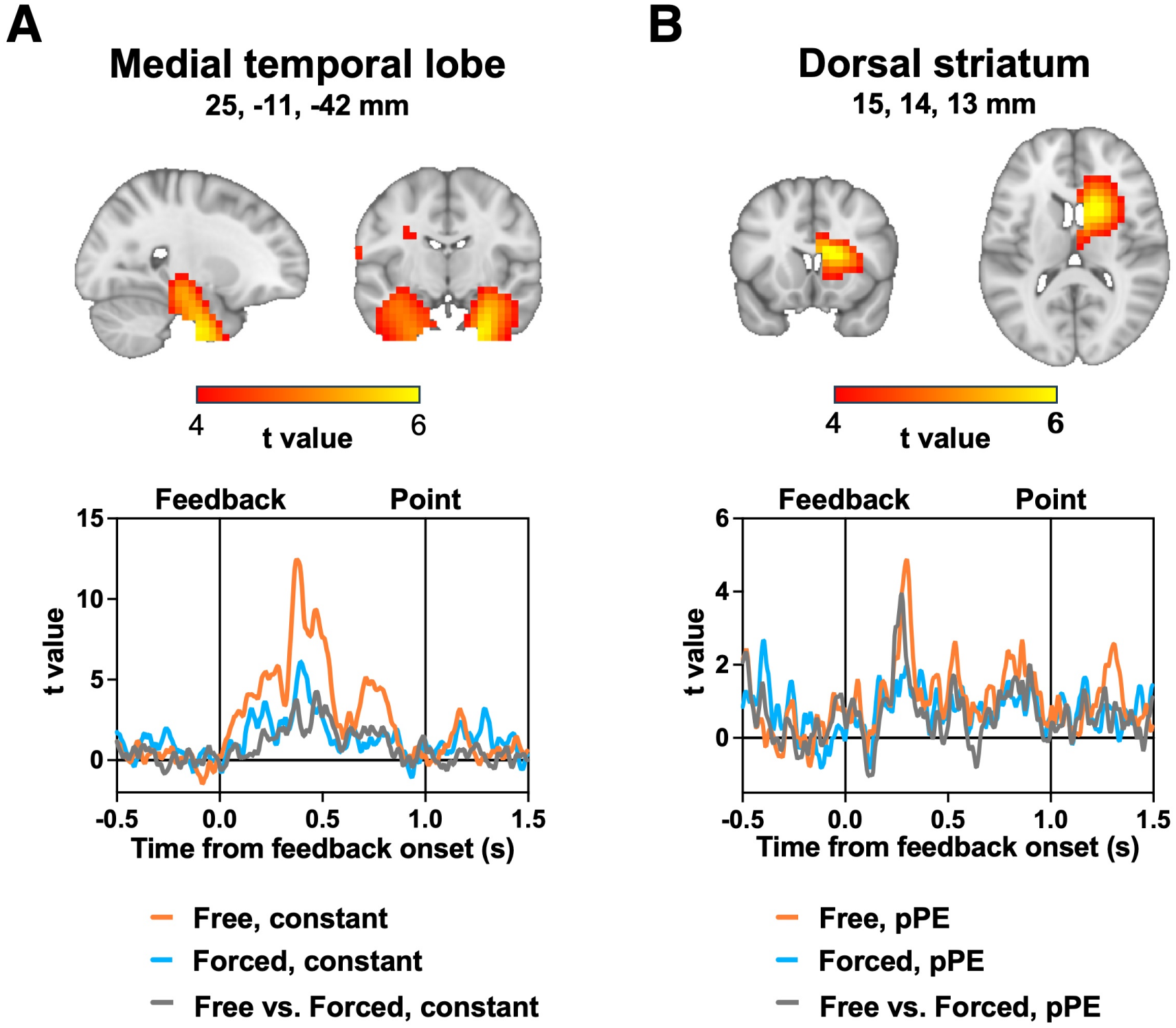
Brain regions exhibiting differential responses between free- vs. forced-choice conditions during the feedback period, when the effect of reaction times are regressed out. **(A)** Responses in the medial temporal lobe differed between the two conditions. **(B)** Responses in the dorsal striatum correlated with the positive prediction error differed between the two conditions. Peak Montreal Neurological Institute coordinates given are of local maxima. pPE: positive prediction error (PE).

**Supplementary Figure 14.**
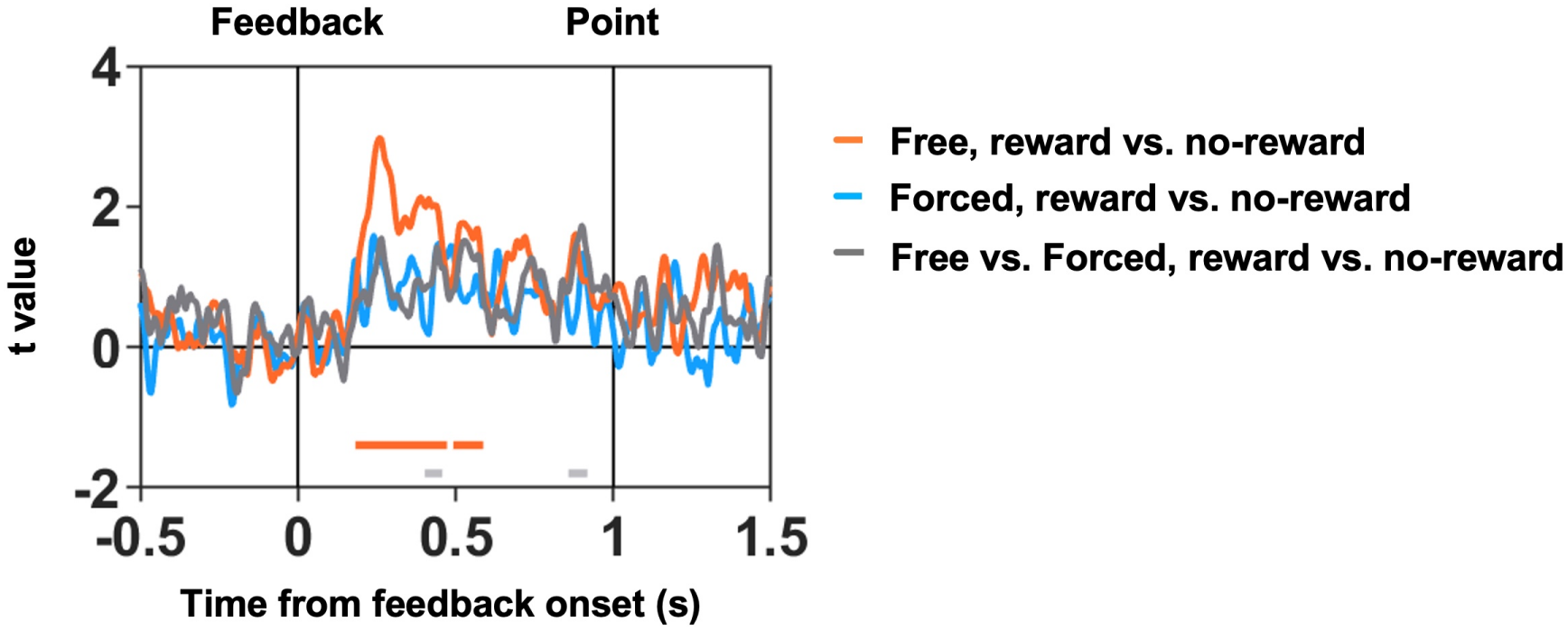
Time-course of t value calculated with the source level GLM in the anterior striatum, correlated with the binary variable coding the feedback type (i.e., 1 as a reward and 0 as a no-reward outcome), between free- vs. forced-choice conditions during the feedback period. The colored horizontal lines at the bottom of each plot depict time points with *P <* 0.05 (light colors) and *P <* 0.001 (dark colors) derived from cluster-based permutation tests pPE: positive prediction error (PE), nPE: negative PE, aStriatum: anterior striatum

**Supplementary Figure 15.**
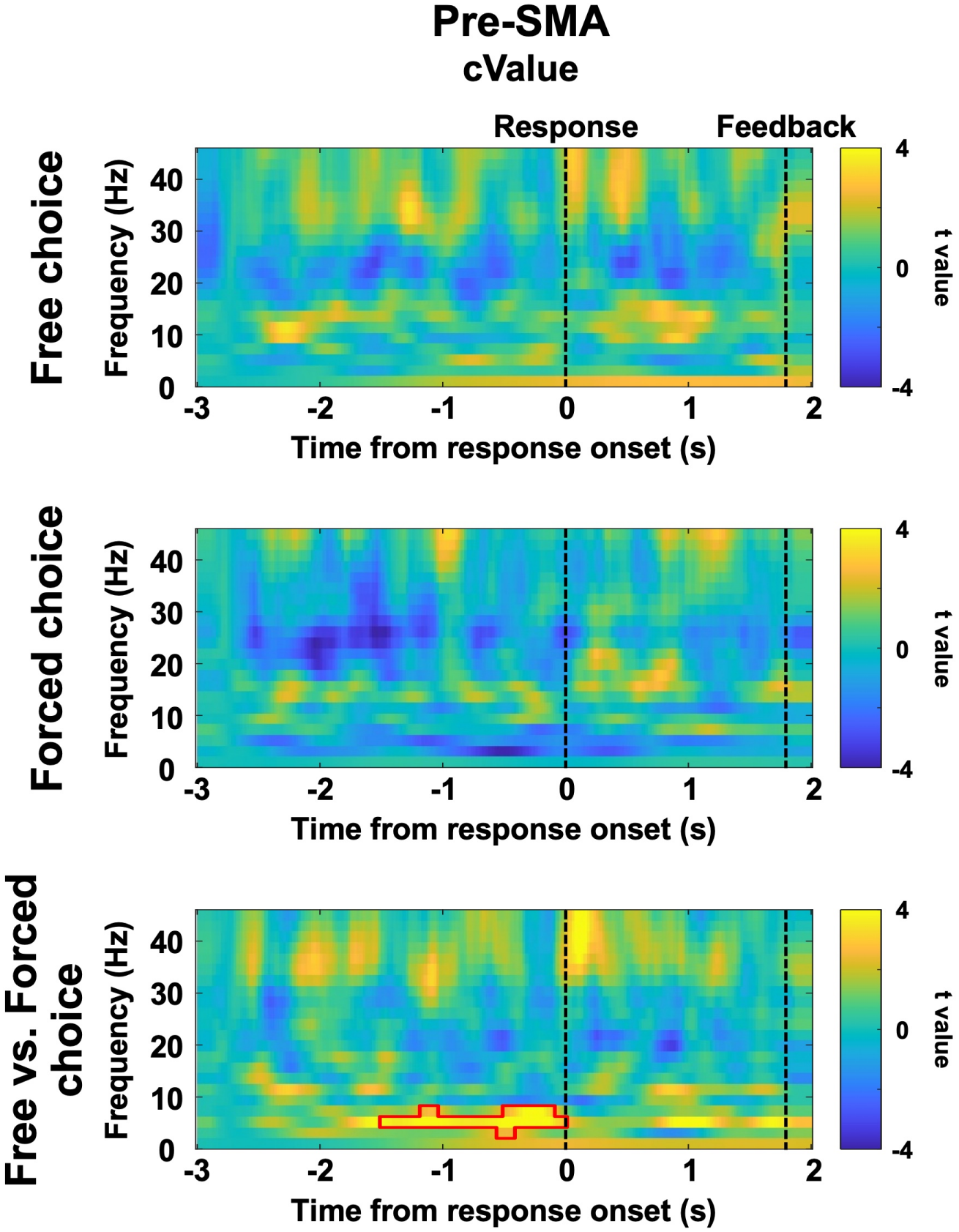
Temporal frequency analysis. Mean spectrogram plot of the pre-SMA activity correlated with the chosen action values (cValue) during the action-execution period in the free- and forced-choice conditions and their differences, when the effect of reaction times are regressed out. Red contours outline clusters with *P <* 0.05, as determined by the two-dimensional (2D) cluster-based permutation test. cValue: chosen action value

**Supplementary Table 1.** Estimated reinforcement learning parameters in the free choice conditions

|  | α1 | α2 | *β* | α_forget | φ | τ |
|---|---|---|---|---|---|---|
| Model 1 | 0.119 ± 0.111 |  | 1.674 ± 1.277 |  |  |  |
| Model 2 | 0.099 ± 0.085 |  | 1.829 ± 1.315 | 0.316 ± 0.156 |  |  |
| Model 3 | 0.157 ± 0.126 |  | 1.437 ± 1.177 |  | 1.584 ± 2.199 | 0.484 ± 0.279 |
| Model 4 | 0.147 ± 0.117 |  | 1.526 ± 1.171 | 0.413 ± 0.122 | 1.777 ± 2.092 | 0.534 ± 0.279 |
| Model 5 | 0.413 ± 0.162 | 0.213 ± 0.144 | 0.350 ± 0.394 |  |  |  |
| Model 6 | 0.414 ± 0.164 | 0.192 ± 0.133 | 0.352 ± 0.342 | 0.483 ± 0.147 |  |  |
| Model 7 | 0.380 ± 0.154 | 0.261 ± 0.142 | 0.429 ± 0.494 |  | 0.479 ± 2.186 | 0.502 ± 0.255 |
| Model 8 | 0.369 ± 0.142 | 0.252 ± 0.134 | 0.475 ± 0.595 | 0.437 ± 0.115 | 0.506 ± 2.330 | 0.535 ± 0.267 |

**Supplementary Table 2.**
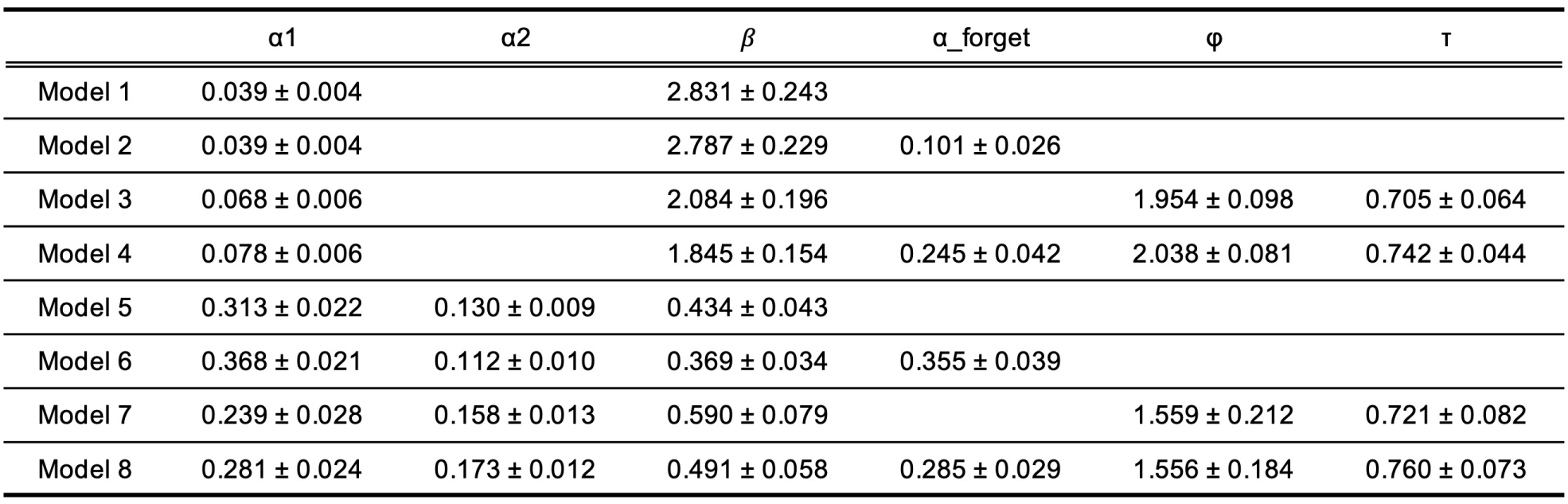
Estimated reinforcement learning parameters in the forced choice conditions

|  | α1 | α2 | *β* | α_forget | φ | τ |
|---|---|---|---|---|---|---|
| Model 1 | 0.039 ± 0.004 |  | 2.831 ± 0.243 |  |  |  |
| Model 2 | 0.039 ± 0.004 |  | 2.787 ± 0.229 | 0.101 ± 0.026 |  |  |
| Model 3 | 0.068 ± 0.006 |  | 2.084 ± 0.196 |  | 1.954 ± 0.098 | 0.705 ± 0.064 |
| Model 4 | 0.078 ± 0.006 |  | 1.845 ± 0.154 | 0.245 ± 0.042 | 2.038 ± 0.081 | 0.742 ± 0.044 |
| Model 5 | 0.313 ± 0.022 | 0.130 ± 0.009 | 0.434 ± 0.043 |  |  |  |
| Model 6 | 0.368 ± 0.021 | 0.112 ± 0.010 | 0.369 ± 0.034 | 0.355 ± 0.039 |  |  |
| Model 7 | 0.239 ± 0.028 | 0.158 ± 0.013 | 0.590 ± 0.079 |  | 1.559 ± 0.212 | 0.721 ± 0.082 |
| Model 8 | 0.281 ± 0.024 | 0.173 ± 0.012 | 0.491 ± 0.058 | 0.285 ± 0.029 | 1.556 ± 0.184 | 0.760 ± 0.073 |

**Supplementary Table 3.**
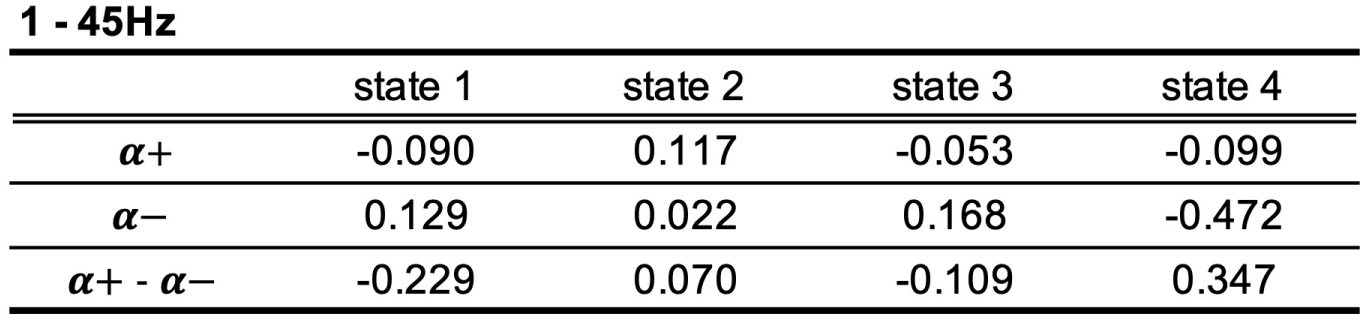
Correlation coefficients (Spearman’s ρ) between learning rates (α) and task evoked occupancy contrast (free vs. forced) during the pre-feedback period in each state in 1–45 Hz MEG signal

|  | state 1 | state 2 | state 3 | state 4 |
|---|---|---|---|---|
| ***α***+ | -0.090 | 0.117 | -0.053 | -0.099 |
| ***α***− | 0.129 | 0.022 | 0.168 | -0.472 |
| ***α***+ - ***α***− | -0.229 | 0.070 | -0.109 | 0.347 |

**Supplementary Table 4.** Correlation coefficients (Spearman’s ρ) between learning rates (α) and task evoked occupancy contrast (free vs. forced) during the feedback period in each state in 1–45 Hz MEG signal

|  | state 1 | state 2 | state 3 | state 4 |
|---|---|---|---|---|
| ***α***+ | -0.249 | 0.235 | 0.175 | -0.112 |
| ***α***− | -0.112 | 0.146 | 0.143 | -0.133 |
| ***α***+ - ***α***− | -0.151 | 0.076 | 0.068 | 0.051 |

**Supplementary Table 5.** Correlation coefficients between learning rates (α) and task evoked occupancy contrast (free vs. forced) during the pre-feedback period in each state in each frequency-band MEG signal

| **1 - 4Hz** |  |  |  |  |
|  | state 1 | state 2 | state 3 | state 4 |
|---|---|---|---|---|
| ***α***+ | -0.127 | -0.078 | 0.291 | -0.028 |
| ***α***− | 0.108 | -0.035 | 0.141 | -0.194 |
| ***α***+ - ***α***− | -0.232 | 0.008 | 0.157 | 0.076 |
| **4 - 8Hz** |  |  |  |  |
|  | state 1 | state 2 | state 3 | state 4 |
| ***α***+ | 0.158 | -0.084 | -0.001 | 0.116 |
| ***α***− | 0.089 | -0.147 | 0.122 | -0.014 |
| ***α***+ - ***α***− | 0.099 | 0.051 | -0.157 | 0.128 |
| **8 - 13Hz** |  |  |  |  |
|  | state 1 | state 2 | state 3 | state 4 |
| ***α***+ | 0.182 | 0.178 | -0.182 | -0.207 |
| ***α***− | 0.196 | 0.159 | -0.455 | 0.017 |
| ***α***+ - ***α***− | -0.001 | 0.084 | 0.202 | -0.223 |
| **15 - 35Hz** |  |  |  |  |
|  | state 1 | state 2 | state 3 | state 4 |
| ***α***+ | 0.107 | 0.091 | -0.128 | -0.026 |
| ***α***− | -0.049 | 0.287 | 0.040 | -0.204 |
| ***α***+ - ***α***− | 0.138 | -0.087 | -0.175 | 0.140 |

**Supplementary Table 6.** Summary of the general linear model (GLM) analysis for the source-reconstructed MEG responses that included the choice context (free vs. forced) and prediction error (positive vs. negative)

|  |  |  |  |  | Peak MNI coordinates |  |  |
| Contrast | Time bin (ms) | Brain region | Cluster size | Max Z statistic | x | y | z |
|---|---|---|---|---|---|---|---|
| Constant effect | 300 - 350 | Left Inferior Frontal Gyrus | 25 | 5.65 | -50 | 9 | 23 |
|  |  | Left Postcentral Gyrus | 4 | 5.80 | -45 | -26 | 63 |
|  | 350 - 400 | Left Angular Gyrus | 5 | 5.41 | -45 | -56 | 53 |
|  | 450 - 500 | Right Parahippocampal Gyrus | 76 | 5.99 | 30 | -11 | -37 |
|  |  | Right Cingulate Gyrus | 4 | 5.22 | 5 | 24 | 13 |
|  |  | Left Temporal Fusiform Cortex | 2 | 5.12 | -30 | -11 | -37 |
|  |  | Frontal Medial Cortex | 2 | 5.54 | 0 | 44 | -32 |
|  |  | Left Planum Temporale | 2 | 5.20 | -55 | -26 | 8 |
| pPE | 250 - 300 | Right Caudate | 29 | 6.43 | 15 | 14 | 13 |
| nPE | - |  |  |  |  |  |  |

## Notes

### Competing Interest Statement

The authors have declared no competing interest.

